# Aging shifts hippocampal synapse phagocytosis from astrocytes to microglia

**DOI:** 10.64898/2026.12.05.771603

**Authors:** Jorge Sanz-Ros, S Akila Parvathy Dharshini, Yu Chen Liu, Inma Cobos

## Abstract

Astrocytes phagocytose synapses in the adult brain, yet how this function changes with age is unresolved. Here we developed a dual-AAV reporter that quantifies astrocytic engulfment of synaptic material in intact tissue, and found a decline of engulfed synaptic puncta in aged hippocampal astrocytes. Spatial transcriptomics across the mouse lifespan identified an early and robust *C4b* upregulation in protoplasmic astrocytes, while complement C4 accumulated on excitatory synapses and microglial engulfment of C4-opsonized synapses increased with age. Aged astrocytes rarely expressed canonical cell-cycle arrest genes and instead showed a graded senescence-associated secretory phenotype (SASP) that scaled with *C4b* and with lower synapse-phagocytosis gene expression, and whose inferred regulators included NF-κB. Inducing senescence in cultured astrocytes reduced synaptosome uptake and increased C4 secretion, and human astrocytes bearing more DNA damage contained less engulfed synaptic material. Astrocyte-specific NF-κB inhibition in aged mice lowered hippocampal C4 and SASP factors, increased astrocytic synapse phagocytosis and reduced microglial engulfment. Thus, aging shifts synapse phagocytosis from astrocytes to microglia, in part through an astrocyte SASP that is reversible in aged mice.

## INTRODUCTION

Glial cells eliminate synapses throughout adult life.^1^ Astrocytes engulf synaptic material through MERTK and MEGF10, and MEGF10-dependent phagocytosis is the dominant route of activity-dependent excitatory synapse elimination in the adult hippocampus, where it is required for long-term potentiation and memory,^2,3^ and is modulated by experience and stress.^4^ Microglia act on synapses opsonized by the classical complement cascade, recognizing deposited C3 fragments through CR3.^5,6^ The routes are not mutually exclusive: complement also drives astrocytic engulfment in disease^7^ and microglia express MERTK.^2^ Blocking complement protects synapses in Alzheimer’s disease (AD) models^8^ and in normal aging.^9^

Microglial IL-1α, TNF and C1q drive astrocytes into a neurotoxic reactive state.^10^ With age, astrocytes acquire a region-dependent neuroinflammatory phenotype that is attenuated in mice lacking these cytokines, with a core across regions comprising *Gfap*, *Serpina3n* and the complement gene *C3*.^11^ A similar disease-associated astrocyte state emerges in AD mouse models and in the aging mouse and human brain.^12^

Synapse elimination is impaired in aged astrocytes with dysregulated autophagy.^13^ How astrocytic synapse phagocytosis changes across the lifespan, and whether it associates with cellular senescence, remain unresolved. Here we combine a pH-sensitive reporter of astrocytic phagocytosis with lifespan spatial transcriptomics, senescence scoring of mouse and human atlases, and astrocyte-restricted NF-κB inhibition. Astrocytic phagocytosis declines in the aged hippocampus as astrocytes upregulate *C4b* and C4 protein accumulates on excitatory synapses, which microglia then engulf. This shift is driven by a graded SASP, and is reversed by suppressing astrocytic NF-κB.

## RESULTS

### Astrocytic synapse phagocytosis declines in the aged hippocampus

Reporters pairing an acid-labile with an acid-resistant fluorophore on a presynaptic protein^14^ make engulfment quantifiable in tissue, and have been applied to astrocytes and microglia in CA1 of healthy and AD model mice.^3,15^ We designed a dual-AAV system to localize engulfed material within the astrocyte volume, and used the PHP.eB capsid for systemic delivery (Fig. 1a). The astrocyte-selective 387m enhancer^16^ drives cytosolic SYFP2 to delineate that volume, and the CaMKIIα promoter drives a Synaptophysin-pHmScarlet fusion in excitatory neurons, trafficking the pH-sensitive fluorophore to presynaptic terminals. pHmScarlet, fused to the cytoplasmic domain of Synaptophysin, is bright at neutral pH and quenched in acidic compartments such as the lysosome, yet remains detectable by anti-RFP immunolabeling. Engulfed material can therefore be read out in any other spectral channel, leaving the green channel for SYFP2 to define cell boundaries and allowing 3D localization within astrocytes.

**Figure 1.**
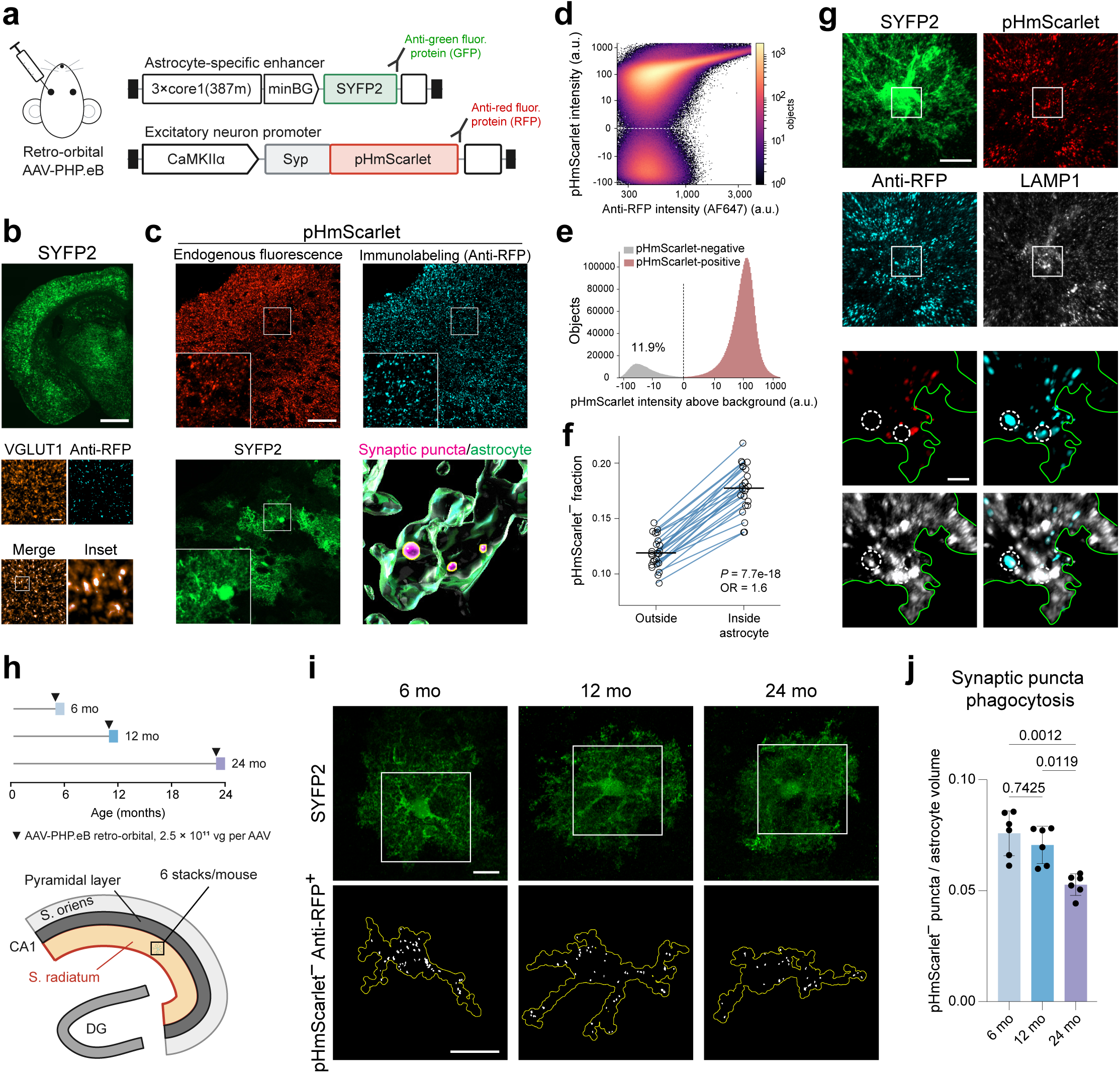
A pH-sensitive dual-AAV reporter reveals reduced astrocytic synapse phagocytosis in the aged hippocampus. **a**, Retro-orbital delivery of two AAV-PHP.eB vectors: synaptophysin fused to pHmScarlet under the CaMKIIα promoter, and SYFP2 under the 3×core1(387m) enhancer with a minimal β-globin intron. **b**, SYFP2 across the brain (top) and anti-RFP colocalization with VGLUT1 in CA1 stratum radiatum (bottom). Scale bars, 1 mm (top), 5 µm (bottom). **c,** Endogenous pHmScarlet and anti-RFP immunolabeling of the same field (top), SYFP2 (bottom left) and a 3D rendering of synaptic puncta (magenta) within an SYFP2⁺ astrocyte territory (green) (bottom right). Scale bar, 40 µm. **d**, Endogenous pHmScarlet intensity against anti-RFP (AF647) intensity for individual anti-RFP⁺ objects, colored by number of objects per bin. The dashed line marks zero pHmScarlet intensity above background. n = 3,465,477 objects from 24 mice (6 z-stacks per mouse). **e**, Distribution of pHmScarlet intensity above background across the same objects, classified as pHmScarlet-negative below zero (grey) or pHmScarlet-positive above zero (red). **f**, Fraction of pHmScarlet-negative objects among anti-RFP⁺ objects lying fully outside or fully inside SYFP2⁺ astrocyte territory. Lines connect the two values from the same mouse; horizontal bars show the group mean. n = 24 mice, all animals in the study. Two-tailed paired *t*-test on per-mouse logit-transformed fractions; odds ratio is the exponentiated mean per-mouse difference in log-odds. **g**, SYFP2, endogenous pHmScarlet, anti-RFP and LAMP1 in CA1 stratum radiatum (top; scale bar, 10 µm). Enlargements of the boxed region (bottom) show the astrocyte territory outline (green) and pHmScarlet-negative, anti-RFP⁺, LAMP1⁺ puncta (dashed circles). Scale bar, 2 µm. **h**, Timeline and sampling. Mice received both AAVs one month before perfusion at 6, 12 or 24 months, with six stacks acquired per mouse in CA1 stratum radiatum. **i**, Representative SYFP2 astrocytes (top) and segmented pHmScarlet-negative, anti-RFP⁺ puncta within the astrocyte mask (bottom). Scale bars, 10 µm. **j**, pHmScarlet-negative puncta per astrocyte volume. n = 6 mice per age; bars show mean ± SD with individual mice overlaid. One-way ANOVA with Tukey’s post hoc test. Tested jointly with the 24-month IκB-SR group of Fig. 4k, with which the 24-month group is shared.

SYFP2 labeled astrocytes throughout the brain, including 43% of CA1 ALDH1L1⁺ astrocytes, with no labeling of IBA1⁺ microglia or other DAPI⁺ cells (Fig. 1b and Extended Data Fig. 1a,b). Anti-RFP⁺ puncta colocalized with VGLUT1 (Fig. 1b), and anti-RFP immunolabeling detected more puncta than endogenous pHmScarlet fluorescence in the same field (Fig. 1c). Across 3,465,477 anti-RFP⁺ objects in 24 mice, 11.9% fell below background pHmScarlet intensity, consistent with delivery to an acidified compartment (Fig. 1d,e). This fraction was independent of z plane, object volume and astrocytic fill intensity (ρ = −0.14 for fill intensity; Extended Data Fig. 1c-f) and rose with the fraction of object volume inside the astrocyte mask, peaking in objects lying entirely within the mask (Extended Data Fig. 1g). The pHmScarlet-negative fraction was higher among anti-RFP⁺ objects lying fully inside SYFP2⁺ territory than fully outside it (Fig. 1f), and contained pHmScarlet⁻ anti-RFP⁺ puncta colocalized with LAMP1 (Fig. 1g).

We therefore used the density of pHmScarlet⁻ anti-RFP⁺ puncta within the astrocyte mask as an index of synapse phagocytosis, applying it at 6, 12 and 24 months, with both AAVs delivered one month before perfusion and six stacks sampled per mouse in CA1 stratum radiatum (Fig. 1h).

Phagocytosis was unchanged between 6 and 12 months and reduced at 24 months (Fig. 1i,j). Contained anti-RFP⁺ puncta fell in aged mice while their degradative fraction was unchanged, arguing against reduced lysosomal acidification, and the decline persisted after normalization to anti-RFP⁺ object and signal density (Extended Data Fig. 1h-k). Substrate availability and astrocyte mask volume were unchanged across ages (Extended Data Fig. 1l-o). This reporter therefore resolves completed phagocytosis in intact tissue, and shows that astrocytic clearance of synaptic material in CA1 declines between 12 and 24 months.

### Spatial transcriptomics links increased astrocytic *C4b* to microglial synapse clearance

To identify the program accompanying this decline, we performed spatial transcriptomics (Xenium; 5,106-gene panel) on coronal forebrain sections at 6, 12 and 24 months, with four mice per age (two males and two females; one section per mouse, 813,252 cells; Fig. 2a,b, Supplementary Fig. 1). We resolved 15 major classes and annotated cortical glutamatergic and GABAergic neurons, hippocampal neurons, immune cells and astrocytes at granular resolution (Fig. 2c, Extended Data Fig. 2, Supplementary Fig. 1h,i). Astrocytes clustered into four subtypes (Fig. 2c): protoplasmic in cortical and hippocampal grey matter, fibrous in white matter, glia limitans predominantly perimeningeal including along the hippocampal fissure, and a diencephalon/amygdala subtype. The latter expressed the GABA and glycine transporters *Slc6a11* and *Slc6a9*, whereas protoplasmic astrocytes expressed less of both and more of the glutamate transporter *Slc1a3* (Fig. 2d). Subtype proportions were stable with age except for an increased fibrous fraction at 24 months (Extended Data Fig. 3a), which tracks the white matter captured in each section.

**Figure 2.**
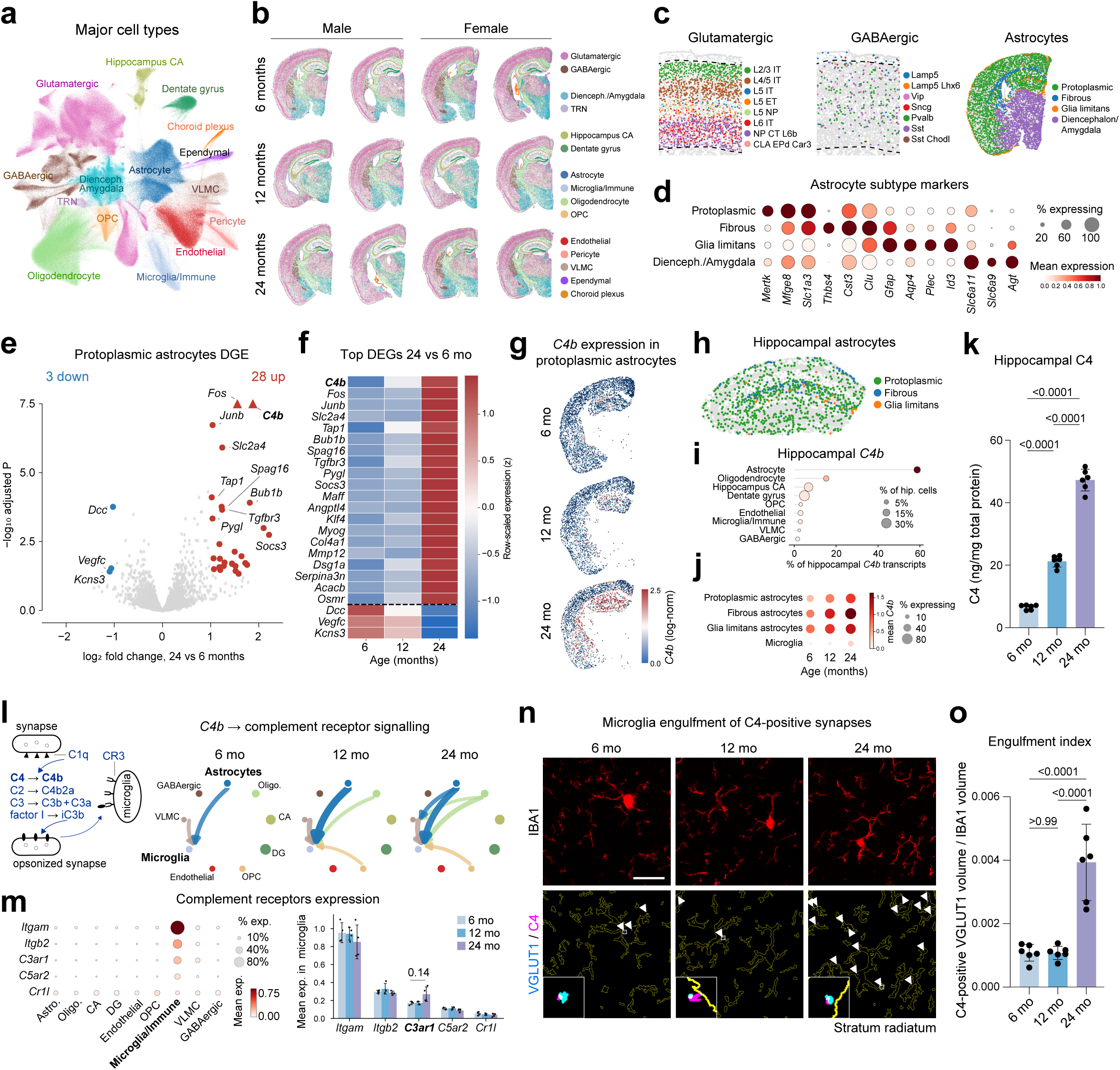
Spatial transcriptomics links increased astrocytic *C4b* to microglial synapse engulfment in the aged hippocampus. **a**, UMAP representation of major cell types in the spatial transcriptomics dataset. **b**, Spatial distribution of major cell types across all 12 coronal sections, two mice per sex per age. **c**, Granular annotation of the glutamatergic, GABAergic and astrocyte classes. **d**, Astrocyte subtype markers. **e,** Differential gene expression in protoplasmic astrocytes, 24 versus 6 months, by pseudobulk with mouse as the replication unit. Red, upregulated; blue, downregulated at adjusted *P* < 0.05 and absolute log₂ fold change ≥ 1; grey, not significant. **f**, Row-scaled expression of the top differentially expressed genes across ages. **g**, Spatial distribution of *C4b* expression in protoplasmic astrocytes. **h**, Hippocampal astrocytes colored by subtype. **i**, Percentage of hippocampal *C4b* transcripts contributed by each cell type; dot size, percentage of hippocampal cells. **j**, Mean *C4b* expression in astrocyte subtypes and microglia across ages. **k**, Hippocampal C4 protein measured by ELISA. n = 6 mice per age; one-way ANOVA with Tukey’s post hoc test. **l,** Left, the classical cascade: C1q binds the synapse, C4 is cleaved to C4b, and sequential C2, C3 and factor I processing generates iC3b, the fragment recognized by microglial CR3. Right, LIANA-inferred C4b-to-complement-receptor signaling in the hippocampus at each age (receivers: *Itgam, Itgb2, C3ar1, C5ar2* and *Cr1l*). Arrows run from the *C4b*-expressing to the receptor-expressing population, colored by source, with width scaling with the mean magnitude score, the average of ligand and receptor expression. Node size scales with cell number. Edges with a mean magnitude score of at least 0.1 are drawn, with the same cut-off at every age. **m**, Complement receptor expression across hippocampal cell types (left) and mean expression in hippocampal microglia at each age (right). n = 4 mice per age; one-way ANOVA per receptor, with *P* values adjusted across receptors by the Benjamini–Hochberg method. **n**, IBA1 and segmented C4-positive VGLUT1 puncta within microglia in CA1 stratum radiatum. Arrowheads, C4-positive VGLUT1 puncta inside the IBA1 mask. Scale bar, 20 µm. **o**, C4-positive VGLUT1 volume per IBA1 volume. n = 6 mice per age; one-way ANOVA with Tukey’s post hoc test. Tested jointly with the 24-month IκB-SR group of Fig. 4m, with which the 24-month group is shared. In **d**, **j** and **m**, dot size indicates the percentage of cells expressing and color the mean expression. In **k**, **m** and **o**, bars show mean ± SD with individual mice overlaid.

We focused on protoplasmic astrocytes, the subtype that engulfs synapses. Differential expression identified 28 upregulated and 3 downregulated genes at 24 versus 6 months (Fig. 2e). *C4b*, the mouse gene encoding complement C4, increased progressively across ages: it was the only gene upregulated at 12 months (adjusted *P* = 0.005) and among the most significantly upregulated at 24 months (Fig. 2e,f). An upregulation of *C4b* is also present in all six astrocyte supertypes of an independent brain-wide mouse aging atlas.^17^ Other upregulated genes were stress– and inflammation-associated (*Maff*, *Socs3*, *Tap1*, *Fos*, *Junb*), while genes supporting homeostatic astrocyte functions were downregulated (*Dcc*, *Vegfc* and *Kcns3*). Fibrous astrocytes (*A2m*, *Osmr*, *Vim*, *Serpina3n*, *S1pr3*, *Icam1*), glia limitans astrocytes (*Osmr*, *Ccn1*, *Serpina3n*, *Gpnmb*, *Socs3*) and microglia (*Apoe*, *Cst7*, *Itgax*, *Lpl*, *Axl*, *Cybb*) acquired overlapping inflammatory signatures with age (Extended Data Fig. 3c-i). All four glial populations shared a pro-inflammatory core of TNFα-NF-κB, IL6/JAK/STAT3 and interferon signaling, with p53 signaling additionally enriched in astrocytes (Extended Data Fig. 3j-m).

Upregulation of *C4b* by protoplasmic astrocytes was highest in the hippocampus (Fig. 2g), where astrocytes were the dominant source of *C4b*, contributing ∼60% of transcripts (Fig. 2h,i and Extended Data Fig. 3b). Mean *C4b* rose with age in protoplasmic, fibrous and glia limitans astrocytes while remaining negligible in microglia (Fig. 2j). Total hippocampal C4 protein rose 3.2-fold by 12 months and 7.2-fold by 24 months (Fig. 2k).

Because C4 acts upstream of C3 deposition, and deposited C3 fragments are recognized by microglial CR3,^6,18^ we asked which hippocampal cells are positioned to receive this signal. Co-expression-based ligand-receptor inference identified astrocytes as the principal source and microglia as the principal receiver of C4 signaling, consistent with a cascade from astrocytic *C4b* through the C3 convertase to C3b/iC3b and microglial CR3. This inferred interaction strengthened with age (Fig. 2l). Microglial complement receptor expression levels were unchanged (Fig. 2m), suggesting that the increase in engulfment reflects ligand availability rather than receptor abundance.

Airyscan super-resolution microscopy resolved C4 deposition onto synapses and microglial engulfment of C4-opsonized synapses across the lifespan. C4 formed puncta colocalizing with VGLUT1, PSD95 and C1QA in both mouse and human hippocampus (Extended Data Fig. 4a). C4 colocalization with VGLUT1 exceeded a shifted-C4 null in every mouse and was constant across ages (Extended Data Fig. 4b). Total C4 rose 1.8-fold and the proportion of VGLUT1 puncta carrying C4 1.9-fold at 24 months (Extended Data Fig. 4c,d). C4-positive VGLUT1 material within IBA1⁺ microglia increased 3.6-fold per IBA1 volume at 24 months (Fig. 2n,o), as did its fraction of all engulfed VGLUT1 (Extended Data Fig. 4e). Microglial mask volume was unchanged, with 20% fewer IBA1 profiles per stack in aged mice (Extended Data Fig. 4f,g). Thus, astrocyte-derived C4 accumulates on hippocampal synapses as astrocytic phagocytosis declines, and microglia engulf the opsonized material.

### An astrocyte senescence-associated secretory state lowers phagocytosis and raises C4

Because the signature of aged protoplasmic astrocytes resembles the SASP, we asked whether an induced senescent state is sufficient to lower synapse phagocytosis and raise C4. To induce stable cell-cycle arrest, we treated C8-D1A astrocytes with palbociclib (5 µM, 96 h) or doxorubicin (250 nM, 72 h), distinct inducers that arrest cells at the G1 restriction point and through DNA damage and the p53 response, respectively (Fig. 3a). Both elevated nuclear p21 without reducing cell density (Extended Data Fig. 5a-c). Treated astrocytes internalized fewer pHrodo-labeled synaptosomes than untreated cells (Fig. 3b,c), an uptake abolished by cytochalasin D and therefore actin-dependent (Extended Data Fig. 5d). They also expressed less MERTK and MEGF10 (Fig. 3d,e), while supernatant C4 rose 2.1-fold after palbociclib and 3.0-fold after doxorubicin (Fig. 3f).

**Figure 3.**
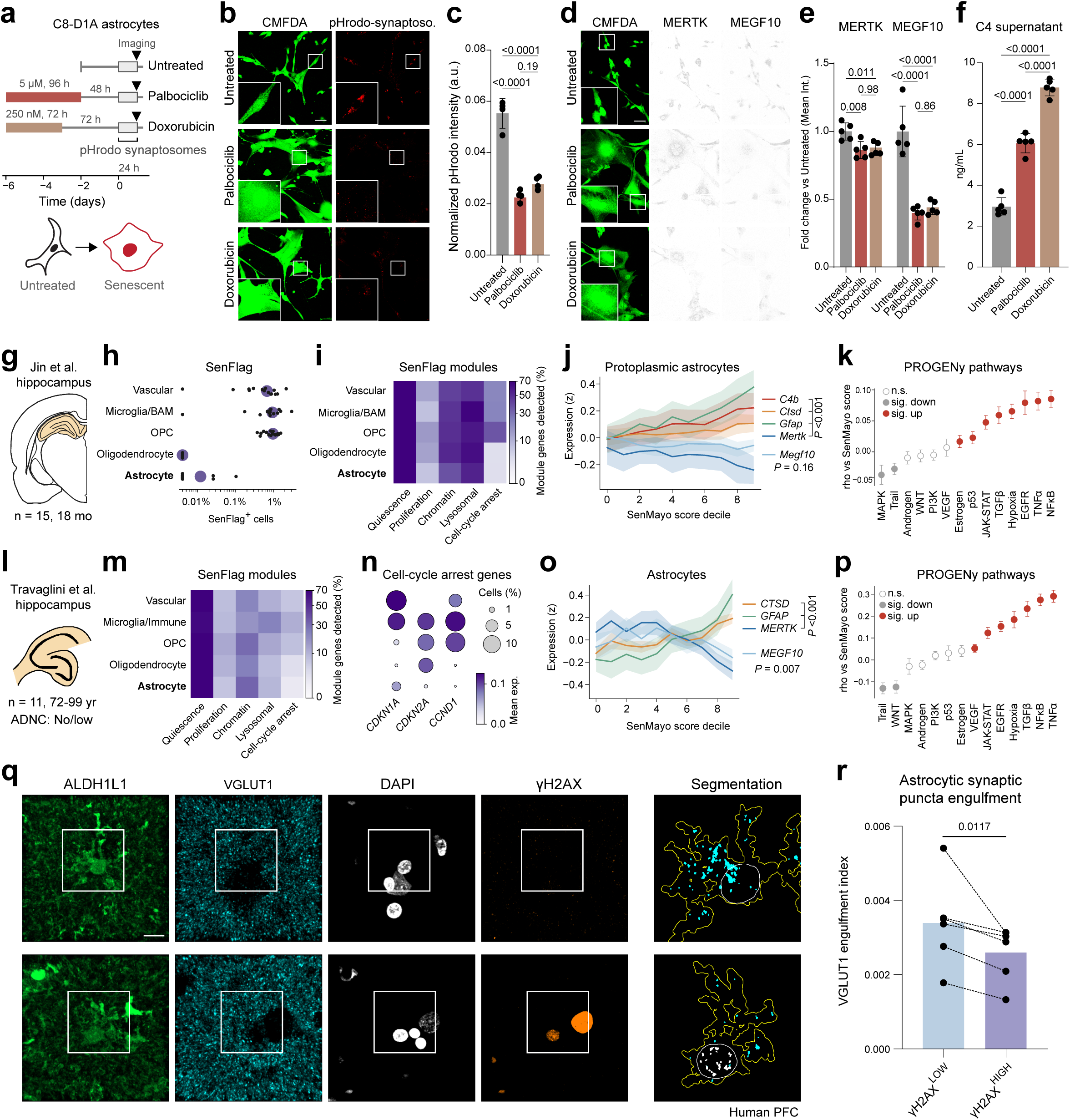
A senescence-associated secretory state in astrocytes lowers synapse phagocytosis and raises C4. **a**, Senescence induction in C8-D1A astrocytes. Palbociclib (5 µM, 96 h) or doxorubicin (250 nM, 72 h), followed by 48 h or 72 h of recovery, then pHrodo-labeled synaptosomes for 24 h before imaging. **b**, CMFDA-labeled astrocytes and internalized pHrodo-synaptosomes. Scale bar, 50 µm. **c**, pHrodo intensity normalized to astrocyte area. n = 4 per group. **d,** MERTK and MEGF10 in CMFDA-labeled astrocytes. Scale bar, 50 µm. **e**, MERTK and MEGF10 mean intensity as fold change over untreated. n = 5 per group. **f**, C4 in culture supernatant measured by ELISA. n = 5 per group. **g**, Mouse hippocampal single-cell dataset from Jin et al., n = 15 mice, 18 months. **h**, Percentage of SenFlag-positive cells by non-neuronal class. **i**, Percentage of genes detected per SenFlag module in each non-neuronal class. **j**, Expression across SenMayo score deciles in protoplasmic astrocytes. Lines, mean of decile means; shading, SEM across mice. Depth-controlled Spearman correlations, Fisher z-transformed and tested by one-sample *t*-test. **k**, Correlation between PROGENy pathway activity and the SenMayo score, computed as in **j**. Error bars, SEM. Filled red, significantly positive; filled grey, significantly negative; open, not significant. **l**, Human hippocampal single-nucleus dataset from Travaglini et al.,^22^ n = 12 donors aged 72 to 99 years with no or low ADNC. **m**, As in **i**, for human non-neuronal classes. **n**, Cell-cycle arrest gene expression by non-neuronal class. Dot size, percentage of cells; color, mean expression. **o**, As in **j**, for human astrocytes; 11 of the 12 donors had astrocytes. **p**, As in **k**, for human astrocytes. **q**, ALDH1L1, VGLUT1, DAPI and γH2AX with astrocyte and synapse segmentation in human prefrontal cortex (PFC), in a γH2AX-low (top) and a γH2AX-high (bottom) astrocyte. Scale bar, 10 µm. **r**, VGLUT1 engulfment index in γH2AX-low and γH2AX-high astrocytes. Lines connect paired values from the same donor. n = 6 donors; paired *t*-test on the log ratio. In **c**, **e** and **f**, bars show mean ± SD with individual replicates overlaid; one-way ANOVA with Tukey’s post hoc test.

To test whether aged astrocytes adopt a similar senescent state in the brain, we applied SenFlag, a signature centered on cell-cycle arrest with chromatin and lysosomal modules,^19^ to a mouse hippocampal single-cell dataset.^17^ Among glial cells, astrocytes and oligodendrocytes had the lowest proportion of cells classified as senescent, in hippocampus and across brain regions at 2 and 18 months (Fig. 3g,h, Extended Data Fig. 5e). Astrocytes also showed the lowest detection of cell-cycle genes of any class (Fig. 3i). This is unlikely to be a depth artifact, since microglia are sequenced at lower depth yet are still flagged. Because arrest markers were this sparse, we scored senescence continuously with SenMayo,^20^ a SASP-centered signature. Across SenMayo deciles in protoplasmic astrocytes, *C4b*, *Ctsd* and *Gfap* increased and *Mertk* decreased, while *Megf10* was unchanged (Fig. 3j). PROGENy^21^ identified NF-κB, TNFα, TGFβ, hypoxia, EGFR, JAK-STAT and p53 as the pathways most strongly correlated with this axis (Fig. 3k).

Human hippocampus showed the same pattern: in donors with no or low Alzheimer’s disease neuropathologic change (ADNC) from the SEA-AD dataset,^22^ astrocytes had the lowest detection of the SenFlag modules (Fig. 3l,m). *CCND1*, whose retained expression distinguishes senescent arrest from quiescence,^19^ was detected in 0.14% of hippocampal astrocytes versus 12.9% of microglia, and in 0.14–0.65% of astrocytes versus 9.6–28.9% of microglia across the ten regions of this dataset (Fig. 3n). *CDKN1A* (encoding p21) was the only arrest gene detected in a measurable fraction of astrocytes (2.74–4.50%; Fig. 3n). Across regions, astrocytes ranked lowest on the cell-cycle arrest module and highest on the chromatin and quiescence modules (Extended Data Fig. 5f). Along the SenMayo axis, *CTSD* and *GFAP* increased while *MERTK* and *MEGF10* decreased (Fig. 3o), with the same pathways correlated with the axis as in mouse (Fig. 3p).

In postmortem human prefrontal cortex, we identified astrocytes with high DNA damage by nuclear γH2AX and quantified VGLUT1 puncta within the 3D astrocyte volume as a readout of engulfment. γH2AX-high ALDH1L1⁺ astrocytes contained less engulfed VGLUT1 than γH2AX-low astrocytes imaged in the same sections (Fig. 3q,r). Aged astrocytes therefore rarely engage canonical cell-cycle arrest, and instead adopt a SASP-dominated state that tracks the loss of phagocytic capacity and the rise in C4.

### Astrocytic NF-κB inhibition restores synapse phagocytosis in aged mice

Senolytics act on the anti-apoptotic machinery that keeps arrested senescent cells alive,^23^ whereas the aged astrocyte program is dominated by secretion rather than arrest. To identify potential regulators, we scored CollecTRI transcription factor regulons by signed enrichment in protoplasmic astrocytes.^24,25^ *Nfkb1* and *Rela* were among the ten most strongly activated of 83 regulons at 24 versus 6 months, together with *Stat1, Rara, Trp63, Stat3, Cebpg, Cebpa, Klf4* and *Foxo3* (Fig. 4a). Most of these regulons were also activated in fibrous astrocytes, glia limitans astrocytes and microglia (Extended Data Fig. 6a). We focused on NF-κB because it is a master regulator of the SASP,^26^ and its inhibition lowers C4 secretion in cultured human astrocytes.^27^

**Figure 4.**
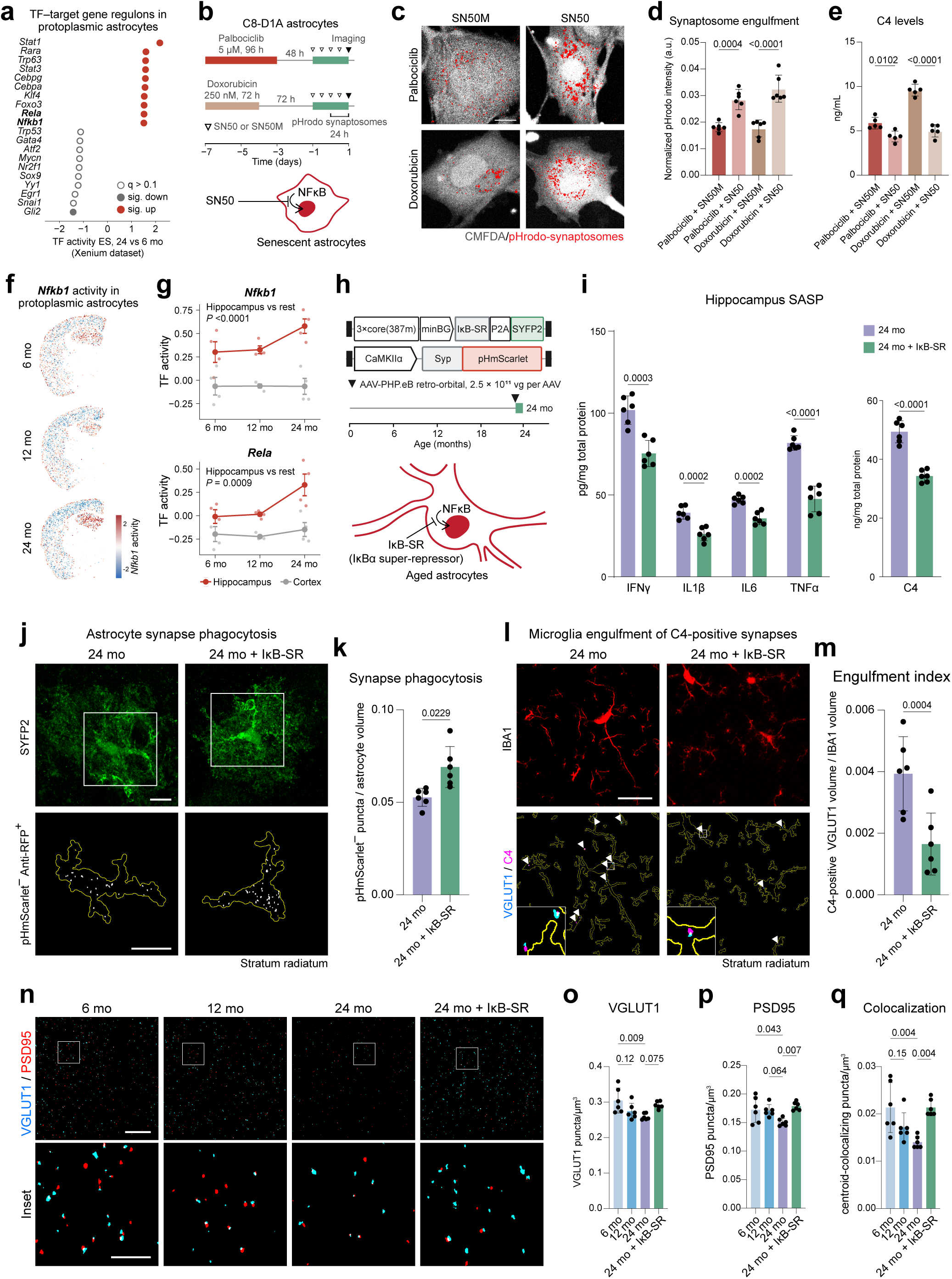
Blocking astrocytic NF-κB lowers hippocampal C4 and increases synapse phagocytosis in aged mice. **a**, Signed gene set enrichment analysis of CollecTRI transcription factor regulons in protoplasmic astrocytes, 24 versus 6 months. Red, significantly increased; grey, significantly decreased; open, q > 0.1. **b**, NF-κB inhibition in senescent C8-D1A astrocytes. Cells treated as in Fig. 3a received the NF-κB nuclear translocation inhibitor SN50 or its inactive analogue SN50M at the times marked, then pHrodo-labeled synaptosomes for 24 h before imaging. **c**, CMFDA-labeled astrocytes and internalized pHrodo-synaptosomes. Scale bar, 10 µm. **d**, pHrodo intensity normalized to astrocyte area. n = 6 per group. **e**, C4 in culture supernatant measured by ELISA. n = 5 per group. **f**, Spatial distribution of *Nfkb1* regulon activity in protoplasmic astrocytes at each age. **g**, *Nfkb1* and *Rela* regulon activity in protoplasmic astrocytes of the hippocampus and cortex. Points, mean ± SEM with individual animals overlaid. n = 4 per age and region; paired *t*-test comparing regions within animal. **h**, AAV-PHP.eB delivery of the IκBα super-repressor. The astrocyte vector expressed IκB-SR and SYFP2 from a P2A-linked cassette under the 3×core1(387m) enhancer; the neuronal vector was as in Fig. 1a. Mice received both AAVs at 23 months and were perfused at 24 months; controls received the SYFP2 vector without IkB-SR. **i**, Hippocampal IFNγ, IL1β, IL6 and TNFα, and C4, measured by ELISA. n = 6 mice per group. Cytokines, multiple unpaired *t*-tests with the FDR controlled by the two-stage step-up method of Benjamini, Krieger and Yekutieli; C4, unpaired t-test with Welch correction. **j**, SYFP2 astrocytes and segmented pHmScarlet-negative, anti-RFP⁺ puncta within the astrocyte mask. Scale bars, 10 µm. **k**, pHmScarlet-negative puncta per astrocyte volume. n = 6 mice per group, tested jointly with the age groups in Fig. 1j, which share the 24-month group. **l,** IBA1 and segmented C4-positive VGLUT1 puncta within microglia. Arrowheads, C4-positive VGLUT1 puncta inside the IBA1 mask. Scale bar, 20 µm. **m,** C4-positive VGLUT1 volume per IBA1 volume. n = 6 mice per group, tested jointly with the age groups in Fig. 2o, which share the 24-month group. **n**, Segmented VGLUT1 (cyan) and PSD95 (red) puncta at 6, 12 and 24 months and in 24-month IκB-SR mice; boxed regions are enlarged below. Scale bars, 20 µm; insets, 5 µm. **o**, VGLUT1 puncta per µm³. **p**, PSD95 puncta per µm³. **q**, VGLUT1–PSD95 colocalization: pairs of VGLUT1 and PSD95 puncta that are each other’s nearest neighbor, with centroids within 0.5 µm, per µm³. In o to q, n = 6 mice per group, each the mean of three stacks. Panels **j** to **n** show CA1 stratum radiatum. In **d**, **e**, **i**, **k**, **m**, and **o** to **q**, bars show mean ± SD with individual replicates overlaid; in **d**, **e**, **k**, **m**, and **o** to **q**, one-way ANOVA with Tukey’s post hoc test.

We first blocked NF-κB nuclear translocation in senescence-induced astrocytes with the cell-permeable peptide SN50, using its inactive analogue SN50M as a control (Fig. 4b). SN50 restored synaptosome uptake in both palbociclib– and doxorubicin-treated cultures (Fig. 4c,d) and reduced C4 and IL6 release (Fig. 4e and Extended Data Fig. 6b). In the spatial dataset, *Nfkb1* and *Rela* regulon activity in protoplasmic astrocytes increased with age and was higher in hippocampus than cortex of the same animal (Fig. 4f,g). Across individual astrocytes, *C4b* expression scaled with both *Nfkb1* (Spearman ρ = 0.18) and *Rela* (ρ = 0.14) activity (Extended Data Fig. 6c). C4 therefore behaves as an astrocytic SASP factor: induced with the secretory state and lost upon NF-κB blockade.

We then tested whether astrocytic NF-κB inhibition reverses this state *in vivo*. We expressed the IκBα super-repressor (IκB-SR), a non-degradable IκBα mutant that sequesters NF-κB in the cytoplasm, under the same astrocyte enhancer as a P2A-linked cassette with SYFP2 (Fig. 4h). Aged mice received this vector or the SYFP2 vector alone, together with the neuronal pHmScarlet reporter, at 23 months and were analyzed at 24 months. The IκB-SR vector labeled about half of ALDH1L1⁺ astrocytes, with no labeling of microglia or other cells (Extended Data Fig. 6d,e). IκB-SR lowered hippocampal IFNγ, IL1β, IL6, TNFα and C4 (Fig. 4i), indicating that astrocytic NF-κB sustains part of the proinflammatory milieu of the aged hippocampus. Total C4, the fraction of VGLUT1 puncta carrying C4 and the C4-positive proportion of engulfed material were all lower than in aged controls (Extended Data Fig. 6f-h). The astrocytic phagocytosis index rose to the level of 12-month-old mice (Fig. 4j,k), and microglial engulfment of C4-opsonized synapses decreased toward the values measured at 6 and 12 months (Fig. 4l,m and Extended Data Fig. 6i,j).

To test whether these changes affect excitatory synapse density, we measured VGLUT1 and PSD95 puncta, and colocalized VGLUT1–PSD95 pairs, in CA1 stratum radiatum (Fig. 4n). At 24 months, VGLUT1 and PSD95 densities were lower than at 6 months (15% and 13%), and colocalized pairs decreased more steeply (34%; Fig. 4o–q). In aged IκB-SR mice, PSD95 and colocalized pairs were higher than in aged controls (Fig. 4p,q), while VGLUT1 followed the same trend without reaching significance (Fig. 4o). Suppressing astrocytic NF-κB in aged mice therefore lowers hippocampal SASP factors and C4, raises astrocytic phagocytosis, reduces microglial engulfment and preserves excitatory synaptic puncta.

## DISCUSSION

Although both astrocytes and microglia eliminate synapses, they act through distinct mechanisms with divergent outcomes. MEGF10– and MERTK-dependent astrocytic phagocytosis is homeostatic in the adult hippocampus, where it is required for long-term potentiation and memory.^2,3^ In contrast, complement-dependent microglial phagocytosis drives forgetting of remote memories in healthy mice^28^ and contributes to early synapse loss in AD models,^8^ whereas genetic ablation of C3 protects against age-related hippocampal synapse loss and impaired plasticity.^9^ Tracking astrocytes across the mouse lifespan, we find that astrocytic synapse phagocytosis in CA1 declines between 12 and 24 months, while protoplasmic astrocytes upregulate *C4b*, C4 accumulates on hippocampal synapses and microglial engulfment of C4-opsonized synapses increases. These data are consistent with a shift from homeostatic astrocytic phagocytosis in the adult to complement-dependent microglial engulfment in the aged hippocampus.

This shift occurs against a background of rising hippocampal cytokines. Complement proteins are low in the adult brain but are induced and deposited onto synapses in disease.^5^ Aberrant complement reactivation drives early synapse loss in amyloid models, where blocking C1q, C3, or CR3 rescues synapses and long-term potentiation,^8^ and in tauopathy, where glial engulfment becomes C1q-dependent and C1q deletion rescues synapse density.^7^ Overexpression of human *C4A* in mice is sufficient to increase microglial engulfment of synapses,^29^ deleting astrocytic C3 prevents microglial synapse engulfment in epileptic mice,^30^ and astrocytic C4b facilitates astrocytic clearance of microglial debris.^31^ We find that astrocytes are the main source of hippocampal *C4b* transcripts and contribute substantially to the C4 pool in the aged hippocampus, whereas microglia are the major source of the initiating component C1q.^8^ Because surface deposition requires C4 cleavage, the punctate C4 signal we detect at synapses that colocalizes with C1q most likely corresponds to covalently bound C4b and its stable degradation product C4d.

Aged mouse astrocytes acquire a neuroinflammatory reactive phenotype, driven in part by microglial IL-1α, TNF and C1q, that overlaps with the disease-associated astrocyte state described in AD models and the aged human brain.^10–12^ How reactive states relate to cellular senescence remains unclear, and the terms are often used interchangeably, although current criteria for each require context-specific definitions and multiple markers.^32–35^ Our data indicate that in normal aging, astrocytes adopt a secretory program, with little evidence of the canonical cell-cycle arrest that characterizes senescence in proliferative lineages. *CCND1*, whose retained expression distinguishes senescent arrest from quiescence, was detected in fewer than 1% of human astrocytes compared with up to 29% of microglia across regions, and astrocytes ranked highest for the quiescence and chromatin modules. *CDKN1A* was the only cell-cycle arrest gene detected in an appreciable fraction of astrocytes, above oligodendrocytes and OPCs. Because p21 can be induced as part of a reversible stress response, its detection does not alone establish senescence; rather, the aged astrocyte signature is consistent with a secretory, stress-associated state.

Under the senotype framework, which classifies senescent states by combinations of hallmarks within lineage and context,^36^ the age-associated astrocyte state we describe is a senotype defined by secretory output, lysosomal and chromatin changes, and high quiescence scores. Such a state is invisible to binary, arrest-anchored classifiers, as the SenFlag modules show^19^ and as reported for astrocytes in the human prefrontal cortex.^37^ Continuous SASP-weighted scoring instead recovered the expected age-associated changes, with *C4b*, *Ctsd* and *Gfap* increasing and *Mertk* decreasing along the SenMayo axis^20^ in both species. Arrest-positive astrocytes may, however, appear under disease-level insults: p16-positive astrocytes and microglia accumulate in tauopathy, and clearing them prevents tau pathology and cognitive decline,^38^ while amygdala astrocytes acquire arrest markers under chronic stress.^39^

Senolytics exploit the anti-apoptotic dependencies that keep arrested senescent cells alive.^23^ Aged astrocytes rarely adopt that state and are therefore poor substrates. Instead, a population-wide senomorphic intervention such as IκB-SR targets secretion rather than survival. NF-κB is a logical target because it is a master regulator of the SASP,^26^ and because sustained NF-κB activity can draw transcriptional coactivators from the super-enhancers that specify cell identity,^40^ a mechanism that could couple the gain of secretory output to the loss of homeostatic astrocyte genes such as *Kcns3*, *Dcc* and *Vegfc*. One month of astrocyte-restricted NF-κB inhibition from 23 months lowered hippocampal SASP factors and C4, raised astrocytic phagocytosis to mid-life values and reduced microglial engulfment of C4-opsonized synapses.

Several questions remain open. *Mertk* and *Megf10* transcripts were unchanged with chronological age, although both fell along the senescence axis and in senescence-induced astrocytes. The cellular mechanisms that limit age-dependent phagocytic capacity, whether receptor availability or engulfment and transport machinery, were not systematically tested, although the unchanged degradative fraction of contained puncta argues against a defect in phagosome maturation. Senescence in culture was induced pharmacologically with palbociclib or doxorubicin, which elicit the cell cycle arrest and secretory program but do not reproduce the astrocyte state of aged tissue. The astrocytes imaged in human tissue were defined by nuclear γH2AX alone, which reports DNA damage rather than senescence.

IκB-SR was expressed in astrocytes, but the cytokines were measured in whole hippocampal lysate. Because microglia are a major source of these cytokines, the reduction probably reflects both less astrocytic secretion and reduced microglial activation downstream of it. Reduced microglial engulfment may have the same mixed origin: less C4 opsonization and a less inflammatory microglial state are both plausible contributors, and C4 is already elevated at 12 months without a significant increase in C4-positive puncta inside microglia. Because only approximately 50% of ALDH1L1⁺ astrocytes expressed the vector, the measured effects underestimate the consequence of complete astrocytic NF-κB inhibition. Since NF-κB is also required for host defense and components of the SASP support synapse homeostasis,^41^ a narrower target than the pathway may be needed.

We scored synaptic puncta density and did not test hippocampal function or memory.

Whether lowering astrocyte-derived C4 alone is sufficient to preserve synapses remains to be tested. Our findings place the glial secretome, rather than the senescent state of individual astrocytes, among the determinants of synaptic fate in the aging brain.

## METHODS

### Postmortem brain tissue

Hippocampus and prefrontal cortex (BA9) from deidentified donors without neurodegenerative disease or other significant brain pathology were obtained from the University of California, Los Angeles, Department of Pathology. AD neuropathology change (ADNC) was evaluated by a neuropathologist using the current consensus criteria from the National Institute on Aging-Alzheimer’s Association (NIA-AA) guidelines for the neuropathologic assessment of Alzheimer disease.^42^ Donor demographics including age, sex, ethnicity, brain weight, and postmortem interval were recorded when available. A total of 6 donors contributed to the study, all with no to low ADNC (52-71 years). Hippocampus was used for colocalization of C4 with synaptic markers (Extended Data Fig. 4a) and prefrontal cortex (BA9) for astrocyte engulfment (Fig. 3q,r).

### Mice

All animal procedures were approved by the Stanford University Administrative Panel on Laboratory Animal Care (APLAC) and conducted in accordance with NIH guidelines and institutional regulations. Male and female mice were used in approximately equal proportions for all experiments to account for sex as a biological variable. Specifically, experimental cohorts consisted of 3 males and 3 females (for n = 6) and 2 males and 2 females (for n = 4). Animals were maintained under standard laboratory conditions on a 12:12 h light/dark cycle with ad libitum access to food and water. Wild-type C57BL/6J mice were purchased from the Jackson Laboratory at the required age and allowed to acclimate before any procedure. Three separate cohorts were used. For spatial transcriptomics, 12 mice were used, 4 per age group at 6, 12 and 24 months. For the synapse phagocytosis reporter and immunohistochemistry, 24 mice were used, comprising 6 per age group at 6, 12 and 24 months and 6 mice at 24 months that received the IκB-SR vector. For ELISA, 30 mice were used, comprising 6 per age group at 6, 12 and 24 months and 6 control and 6 IκB-SR mice at 24 months.

### Viral preparations

All PHP.eB preparations were generated by the Stanford Gene Vector and Virus Core using standard triple-transfection and iodixanol gradient ultracentrifugation. Viral genome titers were quantified by ITR-based qPCR. Working aliquots were stored at –80 °C. Three constructs were used: PHP.eB-CaMKIIα-Syp-pHmScarlet, in which pHmScarlet is fused to the C terminus of synaptophysin to target the pH-sensitive fluorophore to presynaptic terminals; PHP.eB-3×core1(387m)-minBG-SYFP2, in which the 387m astrocyte enhancer drives SYFP2 through a minimal β-globin intron; and PHP.eB-3×core1(387m)-minBG-IκB-SR-P2A-SYFP2, which additionally expresses the mouse IκBα super-repressor upstream of a P2A-linked SYFP2. The 387m enhancer was cloned from Addgene plasmid #208142^43^ and the IκBα super-repressor from Addgene plasmid #22504,^44^ excluding the Flag tag. Astrocyte-restricted expression of a non-degradable IκBα has been used previously to inhibit NF-κB in astrocytes in vivo.^45^

### Viral injections

Mice were anesthetized with isoflurane and received retro-orbital injections of AAVs diluted in 100 µL sterile PBS. Brain-wide transduction was achieved with the PHP.eB capsid.^46^ Mice were perfused 1 month post-injection. For the synapse phagocytosis reporter, mice were co-injected with PHP.eB-CaMKIIα-Syp-pHmScarlet and PHP.eB-3×core1(387m)-minBG-SYFP2 (2.5 × 10¹¹ vg each) at 5, 11 or 23 months of age. For astrocytic NF-κB inhibition, 23-month-old mice were co-injected with PHP.eB-CaMKIIα-Syp-pHmScarlet and PHP.eB-3×core1(387m)-minBG-IκB-SR-P2A-SYFP2 (2.5 × 10¹¹ vg each), with PHP.eB-3×core1(387m)-minBG-SYFP2 as the control vector. Mice used for ELISA were injected on the same schedule.

### Histology

Mice were deeply anesthetized with 2,2,2-tribromoethanol and transcardially perfused with ice-cold saline followed by 4% paraformaldehyde (PFA). Brains were post-fixed for 24 h at 4 °C and cryoprotected in 30% sucrose. Coronal free-floating sections (50 µm) were cut on a sliding microtome and stored in cryoprotectant solution (30% glycerol, 30% polyethylene glycol in PBS) at – 20 °C until processing. Human postmortem brain blocks were immersion-fixed for 72 h in 4% PFA, cryoprotected in 30% sucrose, and sectioned at 50 µm using a sliding microtome. Free-floating sections were stored at –20 °C in cryoprotectant solution. Prior to fluorescent staining, human sections were photobleached for 48 h at 4 °C under broad-spectrum LED illumination to quench endogenous fluorescence.

For IHC, sections were blocked in PBS containing 0.25% Triton X-100, 10% goat serum, and 2% BSA. All primary and secondary antibodies were diluted in PBS containing 0.25% Triton X-100, 2% goat serum, and 0.5% BSA. Primary antibodies were incubated overnight at 4 °C, followed by secondary antibodies for 2 h at room temperature (RT). The following antibodies were used: guinea pig anti-GFP (1:1000, Synaptic Systems, 132 005), rabbit anti-GFP (1:1000, Invitrogen, G10362), chicken anti-RFP (1:1000, Synaptic Systems, 409 006), rabbit anti-VGLUT1 (1:1000, Synaptic Systems, 135 302), chicken anti-VGLUT1 (1:1000, Synaptic Systems, 135 316), mouse anti-VGLUT1 (1:1000, Synaptic Systems, 135 011), guinea pig anti-PSD95 (1:1000, Synaptic Systems, 124 308), mouse anti-C1QA (1:500, Proteintech, 67063-1-PBS), rabbit anti-C4 (1:500, Proteintech, 22233-1-AP), rabbit anti-LAMP1 (1:200, Cell Signaling Technology, 99437), guinea pig anti-IBA1 (1:500, Synaptic Systems, 234 308), chicken anti-ALDH1L1 (1:500, Aveslabs, 78-140), rabbit anti-γH2AX (phospho S139) (1:500, Abcam, ab11174). We used Alexa Fluor 405 goat anti-rabbit (1:200, Invitrogen, A-31556), Alexa Fluor 405 goat anti-mouse (1:200, Invitrogen, A-31553), Alexa Fluor 488 goat anti-rabbit (1:200, Invitrogen, A-11034), Alexa Fluor 488 goat anti-chicken (1:200, Invitrogen, A-11039), Alexa Fluor 488 goat anti-guinea pig (1:200, Invitrogen, A-11073), Alexa Fluor 546 goat anti-rabbit (1:200, Invitrogen, A-11035), Alexa Fluor 546 goat anti-chicken (1:200, Invitrogen, A-11040), Alexa Fluor 647 goat anti-rabbit (1:200, Invitrogen, A-21245), Alexa Fluor 647 goat anti-mouse (1:200, Invitrogen, A-21235), Alexa Fluor 647 goat anti-chicken (1:200, Invitrogen, A-21449) and Alexa Fluor 647 goat anti-guinea pig (1:200, Invitrogen, A-21450) as secondaries. Where indicated, nuclei were counterstained with DAPI (1:2000, ThermoFisher, 62248). After secondary antibody incubation, mouse sections were washed thoroughly in PBS to remove all traces of detergent and treated with TrueBlack Plus Lipofuscin Autofluorescence Quencher (Biotium, 23014) diluted to 1X in PBS for 30 min at RT, followed by washes in detergent-free PBS. Free-floating sections were mounted and coverslipped with ProLong Gold Antifade Mountant (ThermoFisher, P36930).

### Cell culture and senescence induction

C8-D1A astrocytes (ATCC, CRL-2541) were maintained in high-glucose DMEM supplemented with 10% fetal bovine serum and 1% penicillin-streptomycin at 37 °C and 5% CO2, and all experiments were performed between passages 4 and 8. Cells were seeded in 24-well polymer-bottom plates (Cellvis, P24-1.5P-N) and treated 24 h after seeding. Cells destined for senescence induction were seeded at 10,000 cells/cm². Untreated controls were seeded at 20,000 cells/cm² five days later so that all conditions reached comparable density at the assay endpoint; cell number per field was quantified to confirm this. Senescence was induced by one of two independent routes. For CDK4/6 inhibition, cells received palbociclib (5 µM, MedChemExpress, HY-50767) for 96 h followed by 48 h in drug-free medium. For genotoxic stress, cells received doxorubicin (250 nM, MedChemExpress, HY-15142) for 72 h followed by 72 h in drug-free medium. The two schedules were staggered so that all conditions reached the end of the recovery period on the same day, with neither drug present during the subsequent phagocytosis assay. Senescence was confirmed by nuclear p21 immunoreactivity. For NF-κB inhibition, the cell-permeable NF-κB nuclear translocation inhibitor SN50 (50 µg/mL, MedChemExpress, HY-P0151) or its inactive analogue SN50M (50 µg/mL, MedChemExpress, HY-P2670) was added to the medium every 12 h for four doses, beginning 24 h before synaptosome-pHrodo addition.

### Immunocytochemistry

Before fixation, or immediately before synaptosome addition in the phagocytosis assay, astrocytes were labeled with Green CMFDA (5 µM, MedChemExpress, HY-126561) in serum-free medium for 30 min at 37 °C, then washed and returned to their original medium. C8-D1A astrocytes cultured in 24-well polymer-bottom plates were fixed at the assay endpoint. Cultures were washed in warm PBS and fixed in 4% PFA, 4% sucrose (in PBS, pH 7.4) for 15 min at RT. Cells were permeabilized and blocked for 1 h at RT in PBS containing 0.05% Tween-20, 10% goat serum, and 2% BSA.

Primary antibodies were diluted in PBS containing 0.05% Tween-20, 2% goat serum, and 0.5% BSA and incubated for 2 h at RT, followed by secondary antibodies for 1 h at RT. The following antibodies were used: rabbit anti-p21 (1:1000, Abcam, ab188224), goat anti-MERTK (1:500, R&D Systems, AF591) and rabbit anti-MEGF10 (1:500, MilliporeSigma, ABC10). For p21, Alexa Fluor 546 goat anti-rabbit (1:1000, Invitrogen, A-11035) was used as secondary. MERTK and MEGF10 were co-detected in the same wells; because the MERTK antibody is raised in goat, goat serum was replaced with donkey serum at the same concentrations in the blocking and antibody dilution buffers, and Alexa Fluor 546 donkey anti-goat (1:1000, Invitrogen, A-11056) and Alexa Fluor 647 donkey anti-rabbit (1:1000, Invitrogen, A-31573) were used as secondaries. Nuclei were counterstained with DAPI (1:2000,ThermoFisher, 62248).

### Synaptosome preparation and phagocytosis assay

Synaptosomes were isolated from fresh mouse telencephalon using Syn-PER Synaptic Protein Extraction Reagent (Thermo Fisher, 87793). Tissue was rapidly dissected on ice and transferred to ice-cold Syn-PER at 10X (w/v). Samples were homogenized on ice using a pre-chilled glass Dounce homogenizer (10 strokes with the loose pestle followed by 10 strokes with the tight pestle) and centrifuged at 1,200 g for 10 min at 4 °C to remove nuclei and debris. The resulting supernatant was centrifuged at 15,000 g for 20 min at 4 °C to obtain a crude synaptosomal pellet. Synaptosomes were conjugated to pHrodo iFL Red STP ester (Thermo Fisher, P36014) in 0.1 M sodium carbonate (pH 9.0) for 30 min at room temperature with gentle agitation, adapted from a previously described protocol.^10^ Unbound dye was removed by multiple rounds of centrifugation, and pHrodo-conjugated synaptosomes were resuspended in isotonic buffer containing 5% DMSO and frozen at –80°C until use. For the phagocytosis assay, CMFDA-labeled astrocytes received 5 µL of pHrodo-conjugated synaptosomes per well and were incubated for 24 h at 37 °C before imaging. To confirm that pHrodo signal reflected actin-dependent uptake rather than surface binding, cytochalasin D (0.5 or 1 µM, MedChemExpress, HY-N6682) or vehicle was added at the same time as the synaptosomes and maintained for the 24 h incubation.

### ELISA

ELISAs were performed to quantify C4 in astrocyte culture supernatants and hippocampal tissue lysates, and IFNγ, IL1β, IL6 and TNFα in hippocampal tissue lysates. Culture supernatants were collected at the end of the experimental treatments, stored at –80°C, and assayed directly. For tissue measurements, mice were transcardially perfused with ice-cold saline and the hippocampus was dissected and weighed. Tissue was homogenized in PBS at a ratio of 1 g tissue to 10 mL PBS using a glass homogenizer on ice, sonicated with an ultrasonic cell disrupter, and centrifuged at 5,000 g for 5-10 min at 4 °C. Total protein concentration in the supernatant was determined by BCA assay (Thermo Fisher, 23225), and 200 µg of total protein per well, diluted in the assay buffer supplied with each kit, was loaded for all tissue ELISAs. Analyte concentrations were normalized to total protein. All assays were carried out according to the manufacturers’ instructions. For the C4 assays, standards and samples were run in duplicate, and absorbance was measured at 450 nm. The following kits were used: Mouse C4 ELISA for tissue (Novus Biologicals, NBP3-18791), Mouse C4 ELISA for culture supernatants (Biomatik, EKF58397-96T), and arigoPLEX Mouse Proinflammatory Cytokine Multiplex ELISA Kit (IFNγ, IL1β, IL6, TNFα; arigo Biolaboratories, ARG82842). In culture supernatants, only IL6 was confidently detected and measured.

### Image acquisition

Images were acquired with an LSM980 confocal microscope (Zeiss LSM980) unless otherwise stated. Samples from the same experiment were imaged and analysed in parallel, using the same laser power, photomultiplier gain, and detection filter settings. All Airyscan images were acquired at 16-bit depth.

#### Anti-RFP and VGLUT1 colocalization

Images were acquired in Airyscan mode (63×/1.40 oil-immersion objective, 1.3× digital zoom, 2136×2140 pixels, 0.048 µm pixel size, 2× frame averaging, scan speed of 0.37 µs/pixel). Z-stacks were collected at 0.25 µm steps to a depth of 5 µm.

#### Synapse phagocytosis reporter

Images were acquired in Airyscan mode (63×/1.40 oil-immersion objective, 1.8× digital zoom, 1284×1284 pixels, 0.0577 µm pixel size, 2× frame averaging, scan speed of 0.30 µs/pixel). Z-stacks of 61 planes were collected at 0.25 µm steps to a depth of 15 µm. Laser transmission was 0.5% at 488 nm, 3% at 561 nm and 1% at 639 nm, with an Airyscan detector gain of 850 V, held constant across all samples. Six stacks were acquired per mouse in CA1 stratum radiatum.

#### LAMP1 colocalization

Images were acquired in Airyscan SR-8Y mode (63×/1.40 oil-immersion objective, 1.9× digital zoom, 2008×2008 pixels, 0.035 µm pixel size, 2× frame averaging, bidirectional scanning). Z-stacks were collected at 0.25 µm steps to a depth of 10 µm.

#### 387m AAV transduction specificity

Single-plane images were acquired in confocal mode (20×/0.8 air objective, 2.0× digital zoom, 8-bit, 1024×1024 pixels, 0.207 µm pixel size, 2× line averaging, scan speed of 0.34 µs/pixel, unidirectional scanning). Three ROIs were acquired per mouse.

#### C4-opsonized synapses and microglial engulfment

Images were acquired in Airyscan mode (63×/1.40 oil-immersion objective, 1.5× digital zoom, 1428×1428 pixels, 0.062 µm pixel size, 2× frame averaging, scan speed of 0.27 µs/pixel). Z-stacks of 21 planes were collected at 0.25 µm steps to a depth of 5 µm. Three stacks were acquired per mouse in CA1 stratum radiatum.

#### VGLUT1, PSD95, C1QA and C4 colocalization

Images were acquired in Airyscan mode (63×/1.40 oil-immersion objective, 1.3× digital zoom, 2188×2188 pixels, 0.047 µm pixel size, 2× frame averaging, scan speed of 0.36 µs/pixel). Z-stacks of 8 planes were collected at 0.15 µm steps to a depth of 1.05 µm.

#### VGLUT1 and PSD95 synapse density

Images were acquired in Airyscan SR-8Y mode (63×/1.40 oil-immersion objective, 1.3× digital zoom, 1784×1788 pixels, 0.0577 µm pixel size, 2× frame averaging, scan speed of 0.29 µs/pixel, bidirectional scanning). Z-stacks of 21 planes were collected at 0.25 µm steps to a depth of 5 µm. Laser transmission was 0.8% at 488 nm and 1.5% at 639 nm, with an Airyscan detector gain of 700 V, held constant across all samples. Stacks were acquired in CA1 stratum radiatum.

#### Human astrocyte synapse engulfment

Images were acquired in Airyscan mode (63×/1.40 oil-immersion objective, 2.0× digital zoom, 1320×1324 pixels, 0.051 µm pixel size, 2× frame averaging, scan speed of 0.30 µs/pixel, bidirectional scanning). Z-stacks of 61 planes were collected at 0.25 µm steps to a depth of 15 µm. Three γH2AX-high and three γH2AX-low astrocytes were imaged per donor, in the same region of BA9.

#### Cultured astrocytes

Single-plane images were acquired in confocal mode (20×/0.8 objective, 1.0× digital zoom, 8-bit, 1024×1024 pixels, 0.414 µm pixel size, scan speed of 0.51 µs/pixel, unidirectional scanning).

MERTK, MEGF10 and CMFDA images were acquired without averaging; pHrodo-synaptosome, cytochalasin D and p21 images were acquired with 2× line averaging. Three ROIs were acquired per well.

### Image analysis

#### Three-dimensional segmentation of tissue stacks

The following applies to the synapse phagocytosis reporter, C4-positive synapses and microglial engulfment, and human astrocyte synapse engulfment. Stacks were read with bioio and all segmentation was performed in three dimensions on the native voxel grid, with voxel size taken from the file metadata. Background was removed by subtracting a Gaussian blur at a stated physical scale and clipping at zero; smoothing was Gaussian at a stated physical scale; thresholds were Otsu’s method, a multiple of it, or the median plus a multiple of the robust standard deviation (median absolute deviation × 1.4826) estimated from a random sample of voxels. Every morphological footprint was a physically isotropic ellipsoid computed for the anisotropic voxel size, so that a stated radius means the same distance in z as in x and y. Objects were labeled, filtered by volume, and where stated split by watershed on the smoothed intensity volume, with seeds taken as intensity maxima within a physical footprint; intensity rather than distance seeding was used so that two touching puncta are separated even when the merged object has a single distance maximum.

Objects touching the first or last plane of a stack were excluded. For each object, volume, centroid, and the fraction of its voxels lying inside a given mask were recorded, together with intensities corrected by subtracting the median of a surrounding shell that excluded voxels belonging to any other object.

#### Synapse phagocytosis reporter

The astrocyte mask was segmented from the SYFP2 channel after 0.20 µm smoothing and removal of a 3.00 µm background scale, by Otsu threshold followed by 0.30 µm closing. The thresholded volume was then opened by a 0.50 µm radius ball, retaining only structure able to contain a ball of that radius, so the mask comprises the soma and thick proximal processes and does not enclose the neuropil lying between fine processes. Holes were filled, the largest connected component was kept, and components below 1.0 µm³ were discarded. Anti-RFP puncta were segmented after 0.10 µm smoothing and removal of a 0.60 µm background scale, at a threshold of the median plus 6 robust standard deviations, with a minimum volume of 0.02 µm³ and watershed splitting of touching puncta using 0.35 µm seeds. For each punctum, pHmScarlet intensity was measured as the mean, maximum and mean of the brightest 20% of its voxels, each corrected by the median of a 0.30 µm shell surrounding the object. Puncta whose corrected pHmScarlet intensity fell below zero were classified as pHmScarlet-negative. A punctum was counted as contained when every one of its voxels lay within the astrocyte mask, and as outside when none did; partially contained puncta were excluded from the inside-versus-outside comparison.

#### C4-opsonized synapses and microglial engulfment

The microglial mask was segmented from the IBA1 channel after 0.15 µm smoothing, at a threshold of 0.35 × Otsu, followed by 0.30 µm closing and hole filling, discarding components below 1.0 µm³. VGLUT1 and C4 puncta were each segmented after 0.10 µm smoothing and removal of a 0.60 µm background scale, at the median plus 6 robust standard deviations, with a minimum volume of 0.02 µm³ and watershed splitting using 0.45 µm and 0.35 µm seeds respectively. A VGLUT1 punctum was called C4-positive when it overlapped a C4 object at the voxel level. Engulfment was quantified by volume rather than by full containment: each punctum contributed the fraction of its volume lying inside the microglial mask, and the engulfment index is the summed C4-positive VGLUT1 volume within the mask divided by the microglial mask volume. Material at the phagocytic cup is therefore retained rather than discarded. The chance colocalization rate was estimated by translating the C4 mask by six lateral offsets of 6 to 9 µm and repeating the overlap test, and observed colocalization is reported relative to the mean of those shifted controls.

#### VGLUT1 and PSD95 synapse density

VGLUT1 and PSD95 puncta were each segmented after 0.10 µm smoothing and removal of a 0.60 µm background scale, at the median plus 4 and 6 robust standard deviations respectively, with a minimum volume of 0.02 µm³ and watershed splitting using 0.45 µm and 0.35 µm seeds respectively. A synapse was a VGLUT1–PSD95 pair of mutual nearest neighbours, each the closest punctum of the other channel to the other, with centroids no more than 0.5 µm apart in three dimensions; each punctum could belong to at most one synapse. VGLUT1 puncta, PSD95 puncta and synapses were counted in each stack and divided by the imaged volume of the stack and the three stacks of each mouse were averaged.

#### Human astrocyte synapse engulfment

Within each donor, γH2AX-high and γH2AX-low astrocytes were identified by nuclear γH2AX immunoreactivity during acquisition and imaged in the same region of BA9, so that each donor contributed both. The astrocyte at the center of each field was segmented from the ALDH1L1 channel after 0.20 µm smoothing and removal of a 3.00 µm background scale, at a threshold of 0.6 × Otsu, followed by 0.30 µm closing, opening by a 0.35 µm radius ball and hole filling; connected components of at least 200 µm³ were treated as candidate cells. Nuclei were segmented from DAPI after 0.30 µm smoothing by Otsu threshold and 0.40 µm closing, discarding objects below 20 µm³; objects exceeding 400 µm³ were split into touching nuclei by h-maxima on a distance map smoothed at 0.60 µm with a saddle depth of 0.80 µm. The astrocyte’s nucleus was identified as a candidate of 100 to 450 µm³, larger nuclei being neuronal, lying at least 30% within the astrocyte mask; fields in which less than 70% of the nucleus fell within the mask were excluded. VGLUT1 puncta were segmented as above with 0.35 µm seeds, and a punctum was counted as engulfed when every one of its voxels lay within the astrocyte mask. γH2AX foci were segmented after 0.12 µm smoothing and removal of a 0.80 µm background scale, at a fixed intensity threshold of 125 after filtering, with a minimum volume of 0.03 µm³ and 0.40 µm seeds; a focus was called nuclear when at least half its volume lay within the nucleus. Nuclear γH2AX intensity, measured relative to the median of the γH2AX channel outside the nucleus and outside all foci, and the number of nuclear foci were quantified for every imaged astrocyte and confirmed the assignment made at acquisition.

#### 387m AAV transduction specificity

ALDH1L1⁺ astrocytes, IBA1⁺ microglia and all remaining DAPI⁺ cells were counted in single-plane images, and the percentage of each population expressing SYFP2 was quantified manually using the Cell Counter plugin in ImageJ. Three ROIs were analyzed per mouse.

#### Cultured astrocytes

Measurements in cultured astrocytes were made with CellProfiler on single-plane images. pHrodo-synaptosome intensity was normalized to the CMFDA-labeled astrocyte area per image; MERTK and MEGF10 were measured as mean intensity; and nuclei per image and nuclear p21 mean intensity were measured in the senescence validation. The pipelines are available in the code repository.

### Spatial transcriptomics

Mice were transcardially perfused with ice-cold 0.9% saline, brains were post-fixed in 4% paraformaldehyde (PFA) for 24 h at 4 °C, then cryoprotected in 30% sucrose in PBS for 48 h. Brains were embedded in OCT compound and kept frozen at –80 °C. Cryosections were cut at 10 µm using a cryostat and mounted within the fiducial frames of Xenium slides. Twelve sections were profiled, one per mouse, with four mice per age group at 6, 12 and 24 months. The pre-designed 5,006-gene Xenium Prime 5K Mouse Pan Tissue Gene Expression Panel was used together with a 100-gene custom add-on panel, along with the Cell Segmentation Add-on Kit for multimodal segmentation.

Sections were processed on the Xenium Analyzer with v2 chemistry, imaging at a z-step of 3.0 µm and a pixel size of 0.2125 µm. Cell segmentation combined boundary staining (ATP1A1, CD45 and E-cadherin), interior staining (18S RNA) and nucleus expansion of 5.0 µm where no boundary or interior signal was available. Transcript decoding, cell calling and assignment of transcripts to cells were performed with Xenium Onboard Analysis version 4.0.1.0.

### Spatial transcriptomics analysis

Xenium outputs were read with spatialdata-io and merged into a single AnnData object. Each Xenium output was recorded as a batch, and outputs containing more than one section were split into samples using cell-ID selections exported from Xenium Explorer; cells falling outside every selection were discarded. Quality-control metrics were computed with Scanpy, and the contribution of negative control probes and negative control codewords to total signal was recorded for each section. Cells with fewer than 100 transcripts and genes detected in fewer than 100 cells were removed, leaving 813,252 cells.

Raw counts were retained, then normalized to 1,000 counts per cell and log1p-transformed; the log-normalized matrix was stored as the reference matrix for all downstream expression plots. The 2,000 most variable genes were selected with the seurat flavor and scaled to a maximum value of 10 without centering. Principal components were computed on the scaled matrix and integrated across samples with Harmony. A neighborhood graph was built on 50 Harmony components with 50 neighbors, followed by UMAP embedding and Leiden clustering at resolution 0.8 using the igraph implementation with two iterations, yielding 29 clusters.

Clusters were annotated manually. Cluster markers were identified by Wilcoxon rank-sum test of each cluster against all others, and each cluster was assigned to a major cell type on the basis of those markers together with its spatial position in the tissue. Selected major cell types were then subclustered to resolve subtypes: the log-normalized matrix of the selected cells was taken, genes detected in fewer than 3 cells were removed, the 1,000 most variable genes were reselected and scaled as above, and principal components, Harmony integration, a 30-neighbour graph on 30 components, UMAP and Leiden clustering at resolution 0.5 were recomputed within the selection. Subclusters were named from their markers and spatial position, and the final annotation used the subtype where one was assigned and the major cell type otherwise.

Marker genes for dot plots were selected automatically from the Wilcoxon results. For each class, the 30 highest-scoring genes across major cell types, or the 40 highest-scoring genes within a set of subclasses, were taken among those with adjusted *P* < 0.05 and positive log fold change; genes appearing on only one class’s list were preferred, and three genes per class were shown without repetition. In dot plots, dot size indicates the percentage of cells in the group with non-zero expression and color indicates the group mean expression, scaled from 0 to 1 across groups for each gene.

### Differential expression and pathway analysis

Differential expression was performed on pseudobulk profiles. For each cell group tested, counts were summed per sample with decoupler, giving one pseudobulk profile per animal, each required to have at least 10 cells and 1,000 counts. Genes were then filtered condition-blind, retaining those with at least 100 counts summed across all pseudobulk profiles and non-zero counts in at least 6 profiles; *Xist* was excluded as collinear with the sex covariate. Filtered counts were analyzed with PyDESeq2 using the design ∼ age + sex. *P* values from the Wald test were adjusted by the Benjamini–Hochberg method with independent filtering, and genes with adjusted *P* < 0.05 and absolute log₂ fold change ≥ 1 were called differentially expressed.

Gene set enrichment used the Wald statistic from each DESeq2 contrast as the ranking metric. Genes were ranked in descending order, the mouse hallmark collection (mh.all, MSigDB v2026.1.Mm) was restricted to genes present in the ranking and sets of 15 to 500 genes were tested by preranked GSEA with 5,000 permutations and a fixed seed. The ten most positive and ten most negatively enriched sets by normalized enrichment score are shown per contrast, with FDR *q* values reported for each. Three sets with no plausible interpretation in brain tissue were excluded (spermatogenesis, pancreas beta cells and bile acid metabolism).

Transcription factor activity was assessed in two ways, both using CollecTRI mouse regulons. For contrast-level activity, each regulon with at least 50 targets among the tested genes was scored by signed enrichment: target Wald statistics were multiplied by the regulon’s signed weights and tested against the remaining genes by GSEA. *P* values were corrected across transcription factors by the Benjamini–Hochberg method and regulons with *q* < 0.10 were considered significant. The ten most positive and ten most negative regulons by enrichment score are shown per contrast; *Mycs* was removed as a CollecTRI alias duplicate. For per-cell activity, regulons were restricted to genes present on the panel and scored in each cell by univariate linear model on log-normalized expression, requiring at least 20 targets per regulon. Where per-cell activity was compared against the expression of a gene, that gene was removed from every regulon beforehand so that it could not contribute to the activity it was compared with.

Regional activity was compared within protoplasmic astrocytes by taking the mean per-cell activity of each sample for hippocampal protoplasmic astrocytes and for all remaining protoplasmic astrocytes, most of which lie in the cortex, and testing the two by paired *t*-test within sample, with a one-way ANOVA across ages within the hippocampus. The relationship between transcription factor activity and gene expression was summarized by binning cells into deciles of activity and reporting a Spearman correlation adjusted for sequencing depth.

For spatial maps, gene expression was drawn from zero to the 99.5th percentile of the log-normalized values with expressing cells plotted last, and per-cell activity was z-scored across the selected cells and shown on a diverging scale centered at zero. The share of a gene’s transcripts contributed by each cell group was computed from raw counts.

### Cell-cell communication analysis

Ligand-receptor signaling was inferred separately in each sample. Hippocampal cells of the annotated groups of interest were taken with their log-normalized expression, groups represented by fewer than 20 cells in that sample were excluded, and samples retaining fewer than two groups were skipped. LIANA’s rank aggregate was run on each remaining sample against the mouse consensus resource, and the results were restricted to *C4b* as the ligand and the complement receptors as the targets. Each interaction was scored by its magnitude, the mean of the ligand and receptor expression in the sending and receiving populations respectively, and scores were averaged across the samples of each age group.

For display, self-signaling edges were removed and edges with a mean score of at least 0.1 were drawn, with arrow width and opacity scaled to the score relative to the largest score across all ages so that panels are comparable, and node size scaled to the square root of the number of cells of each type.

### Senescence signatures in published datasets

Published single-cell and single-nucleus datasets were reanalyzed with a single pipeline applied identically to mouse and human data, differing only in gene symbol case and in the species-specific gene lists.

Senescent cells were called with SenFlag.^19^ A cell was called SenFlag-positive when its expression of every chromatin (*Hmgb1*, *Hmgb2*, *Hmgn2*), proliferation (*Nasp*, *Tmpo*, *Lbr*, *Mcm7*, *Smc4*, *Cenpf*, *Rrm2*, *Top2a*, *Atad2*, *Hells*) and quiescence (*Nfia*) gene lay at or below the 75th percentile of its cell class, and it additionally showed non-zero expression of at least one gene from each of four modules: vacuolar ATPase subunits (*Atp6v1g1*, *Atp6v1f*, *Atp6v1e1*), cathepsins (*Ctsd*, *Ctsb*), cyclin D (*Ccnd1*) and cyclin-dependent kinase inhibitors (*Cdkn1a*, *Cdkn2a*). Percentile cut-offs were computed within each cell class, so the criterion is not affected by differences in baseline expression between classes. SenFlag-positive rates were tabulated by class, and by brain region or age group where relevant.

Module detection was summarized per class as the percentage of cells with non-zero expression of each gene in a module, averaged over the genes of that module, for five modules: quiescence, proliferation, chromatin, lysosomal (vacuolar ATPase and cathepsins) and cell-cycle arrest (cyclin-dependent kinase inhibitors and cyclin D). Classes represented by fewer than 200 cells were omitted.

The secretory program was scored with the SenMayo gene set,^20^ using the species-appropriate list and Scanpy’s gene scoring on log-normalized expression. All subsequent analyses were restricted to one cell class at a time and to donors contributing at least 200 cells of that class. For each gene followed along the axis, a Spearman correlation against the SenMayo score was computed within each donor, both unadjusted and adjusted for the number of genes detected per cell; per-donor correlations were Fisher z-transformed, averaged, and tested against zero by a one-sample *t*-test. For display, expression was z-scored across the retained cells, each donor’s cells were binned into deciles of their own SenMayo score, and the mean of the per-donor decile means is shown with the standard error across donors.

Pathway activity was inferred per cell by univariate linear model on PROGENy footprints,^21^ restricted to genes present in the dataset. Footprints of the top 500 target genes per pathway were used rather than the default 100, because in sparse single-cell and single-nucleus data too few of the top-100 targets were detected per cell to score a pathway reliably. Each pathway’s activity was correlated with the SenMayo score within donor and adjusted for the number of genes detected, then combined across donors as above. Because the SenMayo gene set and several PROGENy footprints share members, the analysis was repeated after removing the shared genes from each footprint. The overlap is concentrated in the two most strongly correlated pathways: 34 of 471 NF-κB footprint genes and 30 of 475 TNFα footprint genes are SenMayo members, against eight or fewer for every other pathway. The association is attenuated when shared genes are removed but retains its sign and significance. *C4A* and *C4B* were not analyzed in the human datasets. The two paralogues share 99% nucleotide identity and are distinguished by five nucleotide changes in exon 26, within a copy-number-variable region of the MHC in which two to eight *C4* copies may be present per diploid genome. Reads cannot therefore be assigned unambiguously between them by short-read alignment to a single reference, and detection of both genes was sparse and inconsistent across donors.

### Statistical analysis

Statistical analyses of experimental measurements were performed in Prism 10 (GraphPad Software); analyses of transcriptomic data were performed in Python as described in the preceding sections. Sample sizes were chosen based on previous publications in the field. Biological replicates were analyzed to assess the biological variability and reproducibility of data; the replication unit for each experiment is stated in the corresponding figure legend and is the mouse for *in vivo* measurements, the donor for human tissue, and the independent culture for *in vitro* measurements. Mice from all age groups and conditions were processed together, and mice were randomly assigned to experimental groups. Male and female mice were used and sex was balanced across groups. Sex was included as a covariate in the differential expression models, and *Xist* was excluded from those models as collinear with it. Investigators were blinded to experimental groups during data acquisition and analysis whenever feasible. Samples were tested for normality using the Shapiro-Wilk normality test and for homoscedasticity using the F-test or Brown-Forsythe test. Outliers were screened using the ROUT method (Q = 1%) and no data points were excluded.

Unless otherwise stated, data were analyzed by *t*-test or one-way ANOVA followed by post hoc Tukey’s test. The comparison of pHmScarlet-negative fractions inside and outside the astrocyte territory was made by two-tailed paired *t*-test on per-mouse logit-transformed fractions, and the accompanying odds ratio is the exponentiated mean per-mouse difference in log-odds.

Hippocampal SASP cytokines were compared by multiple unpaired *t*-tests with the false discovery rate controlled by the two-stage step-up method of Benjamini, Krieger and Yekutieli. Complement receptor expression in microglia was tested by one-way ANOVA per receptor with *P* values adjusted across receptors by the Benjamini-Hochberg method.

Where the 24-month control group is shared between an aging comparison and the IκB-SR comparison, both are reported from a single ANOVA across all four groups with Tukey’s post hoc test, rather than from separate tests on overlapping data. This applies to Fig. 1j and 4k, to Fig. 2o and 4m, to Extended Data Fig. 1h-o, and to Extended Data Fig. 4c-g and 6f-j.

Differences were considered significant when *P* < 0.05. Data are presented as mean ± SD unless otherwise stated in the figure legends. Statistical details of experiments are described in the figure legends.

## MATERIALS AVAILABILITY

Plasmids and AAV preparations generated in this study are available from the corresponding author on request.

## DATA AVAILABILITY

The processed spatial transcriptomics data is available at https://zenodo.org/records/24847335. The deposition comprises the annotated AnnData object used for all analyses and an html viewer for interactive exploration of the dataset.

Raw imaging data are available from the corresponding author on request. This study reanalyzed previously published datasets. The mouse brain-wide ageing single-cell dataset is available through the Allen Brain Cell Atlas at https://portal.brain-map.org/atlases-and-data/bkp/abc-atlas. The human single-nucleus dataset is available through the Seattle Alzheimer’s Disease Brain Cell Atlas at https://registry.opendata.aws/allen-sea-ad-atlas and the public bucket s3://sea-ad-single-cell-profiling.

## CODE AVAILABILITY

The analysis code used in this study is available at https://github.com/jsanzros/astrocyte-aging, an interactive spatial transcriptomics data viewer is available at https://jsanzros.github.io/astrocyte-aging/spatial-viewer.html.

## ACKNOWLEDGEMENTS

We thank Nicholas Reid and the Stanford GVVC team for their assistance with plasmid and AAV generation. We also thank Gordon Wang for his help with the microscopy setup and the Stanford Neuroscience Microscopy Service.

## AUTHOR CONTRIBUTIONS

Conceptualization, J.S-R. and I.C.; methodology, J.S-R.; investigation, J.S-R. and Y.C.L.; data curation, J.S-R.; formal analysis, J.S-R. S.A.P.D.; writing – original draft, J.S-R.; writing – review & editing, J.S-R. and I.C.; funding acquisition, J.S-R. and I.C.; resources, I.C.; supervision, I.C.

## FIGURE LEGENDS

**Extended Data Figure 1.**
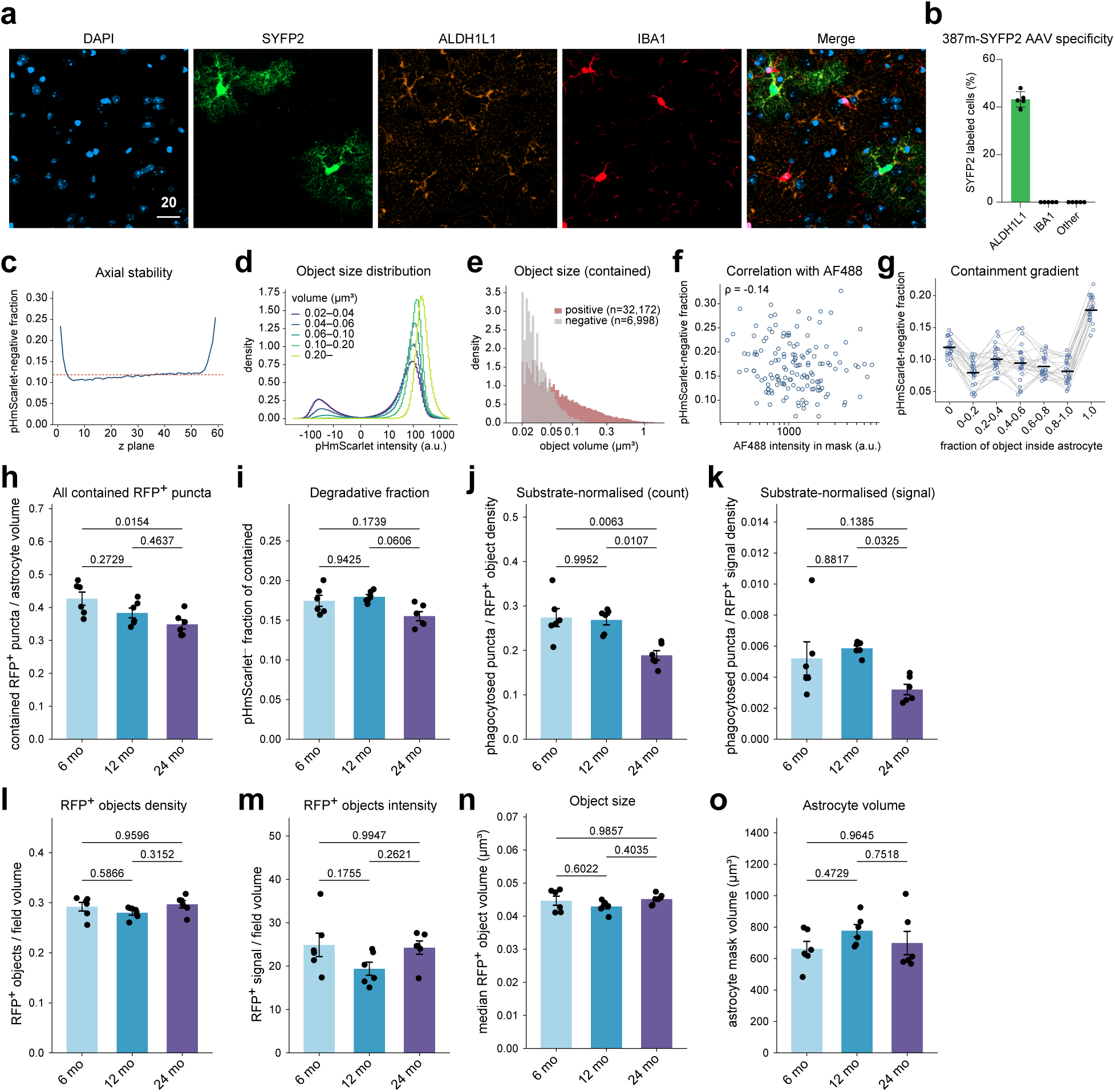
Validation of the dual-AAV synapse phagocytosis reporter. **a**, DAPI, SYFP2, ALDH1L1 and IBA1 in CA1 stratum radiatum. Scale bar, 20 µm. **b**, Percentage of ALDH1L1⁺ astrocytes, IBA1⁺ microglia and all remaining DAPI⁺ cells labeled by the 387m-SYFP2 vector. n = 5 mice. **c**, pHmScarlet-negative fraction across z planes within stacks. Dashed line, overall pHmScarlet-negative fraction. **d**, Distribution of pHmScarlet intensity above background for contained anti-RFP⁺ objects, split by object volume. **e**, Volume distribution of contained anti-RFP⁺ objects classified as pHmScarlet-positive or pHmScarlet-negative. **f**, pHmScarlet-negative fraction against AF488 intensity within the astrocyte mask, one point per stack. ρ, Spearman correlation. **g**, pHmScarlet-negative fraction as a function of the fraction of object volume inside the astrocyte mask. Lines connect values from the same mouse. **h**, All contained anti-RFP⁺ puncta per astrocyte volume. **i**, pHmScarlet-negative fraction of contained anti-RFP⁺ puncta. **j**, Phagocytosed puncta normalized to anti-RFP⁺ object density. **k**, Phagocytosed puncta normalized to anti-RFP⁺ signal density. **l**, Anti-RFP⁺ objects per field volume. **m**, Anti-RFP⁺ signal per field volume. **n**, Median anti-RFP⁺ object volume. **o**, Astrocyte mask volume. Panels **c** to **g** use all 144 stacks from the 24 mice in the study. In **h** to **o**, n = 6 mice per age; bars show mean ± SEM with individual mice overlaid; one-way ANOVA with Tukey’s post hoc test.

**Extended Data Figure 2.**
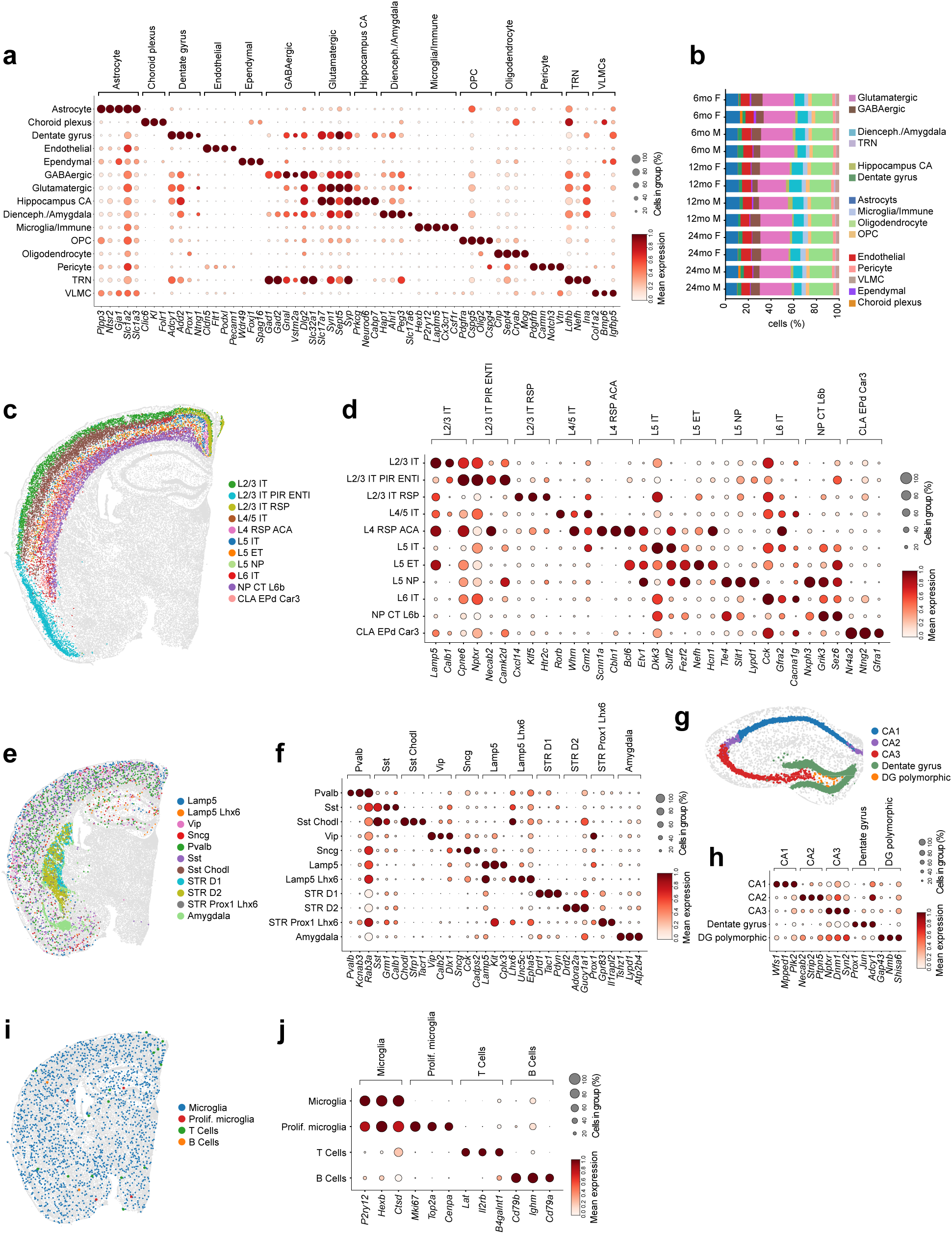
Cell type annotation and composition of the spatial transcriptomics dataset. **a**, Marker gene expression across major cell types. **b**, Cell type composition of each of the 12 sections, two mice per sex per age. **c**, Spatial distribution of glutamatergic subclasses. **d**, Marker gene expression across glutamatergic subclasses. **e**, Spatial distribution of GABAergic subclasses. **f**, Marker gene expression across GABAergic subclasses. **g**, Spatial distribution of hippocampal subclasses. **h**, Marker gene expression across hippocampal subclasses. **i**, Spatial distribution of immune populations. **j**, Marker gene expression across immune populations. In **a**, **d**, **f**, **h** and **j**, dot size indicates the percentage of cells in the group expressing the gene and color the mean expression. **c**, **e**, **g** and **i** show the same representative section from a 6-month male mouse; cells of other classes are grey.

**Extended Data Figure 3.**
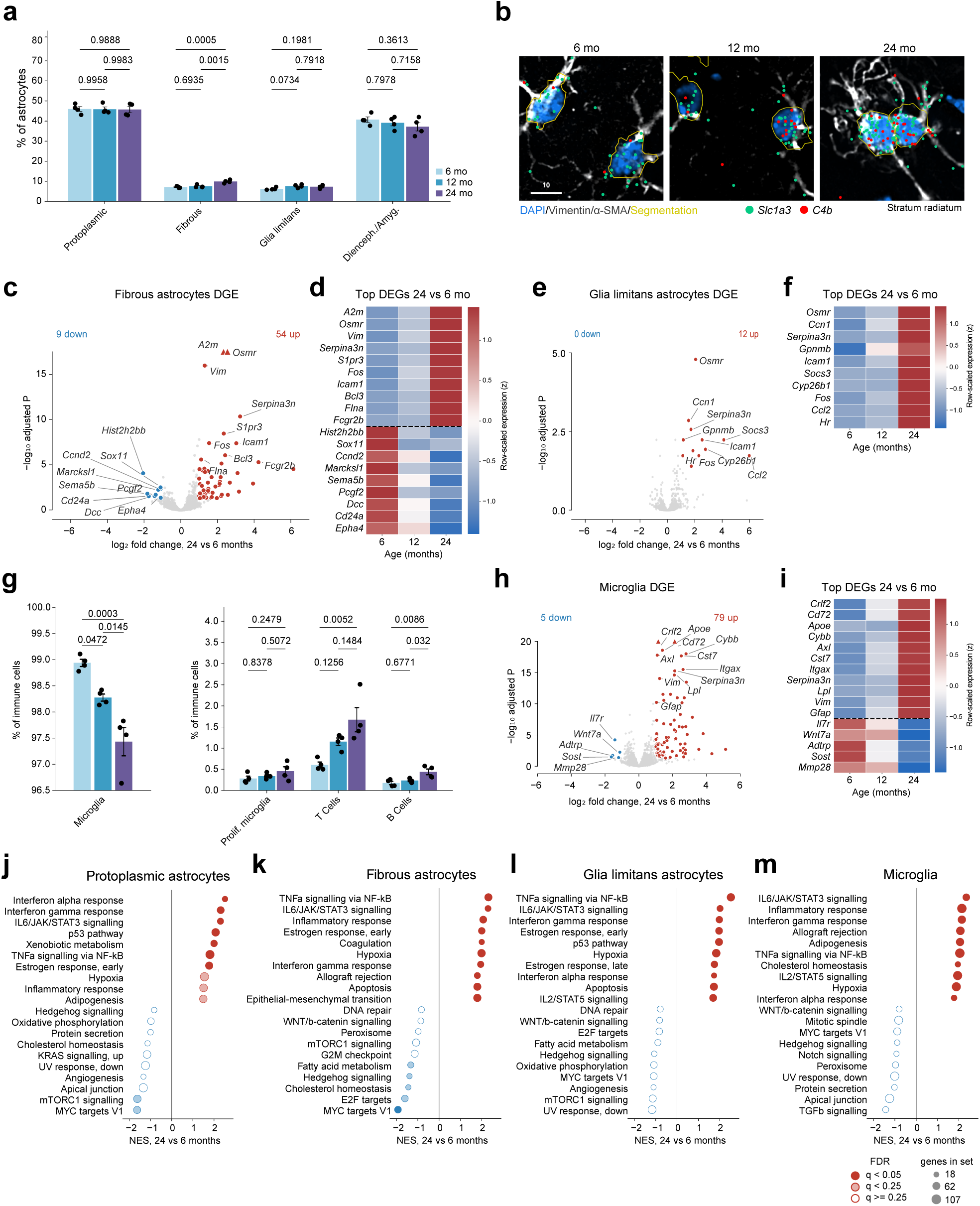
Age-related transcriptional changes in astrocyte subtypes and microglia. **a**, Proportion of astrocytes assigned to each subtype at each age. **b**, *Slc1a3* and *C4b* transcripts in CA1 stratum radiatum, with DAPI, vimentin and α-SMA staining and the cell segmentation outline. Scale bar, 10 µm. **c**, Differential expression in fibrous astrocytes, 24 versus 6 months, colored as in Fig. 2e. **d**, Row-scaled expression of the top differentially expressed genes across ages. **e**, As in **c**, for glia limitans astrocytes. **f**, As in **d**, for glia limitans astrocytes. **g**, Proportion of immune cells assigned to each population at each age, with microglia (left) and the remaining populations (right) on separate scales. **h**, As in **c**, for microglia. **i**, As in **d**, for microglia. **j**-**m**, Hallmark gene set enrichment, 24 versus 6 months, in protoplasmic astrocytes (**j**), fibrous astrocytes (**k**), glia limitans astrocytes (**l**) and microglia (**m**). The ten most positive and ten most negative gene sets by normalized enrichment score are shown. Dot size, number of genes in the set; fill, FDR. In **a** and **g**, n = 4 mice per age; bars show mean ± SEM with individual mice overlaid; one-way ANOVA with Tukey’s post hoc test.

**Extended Data Figure 4.**
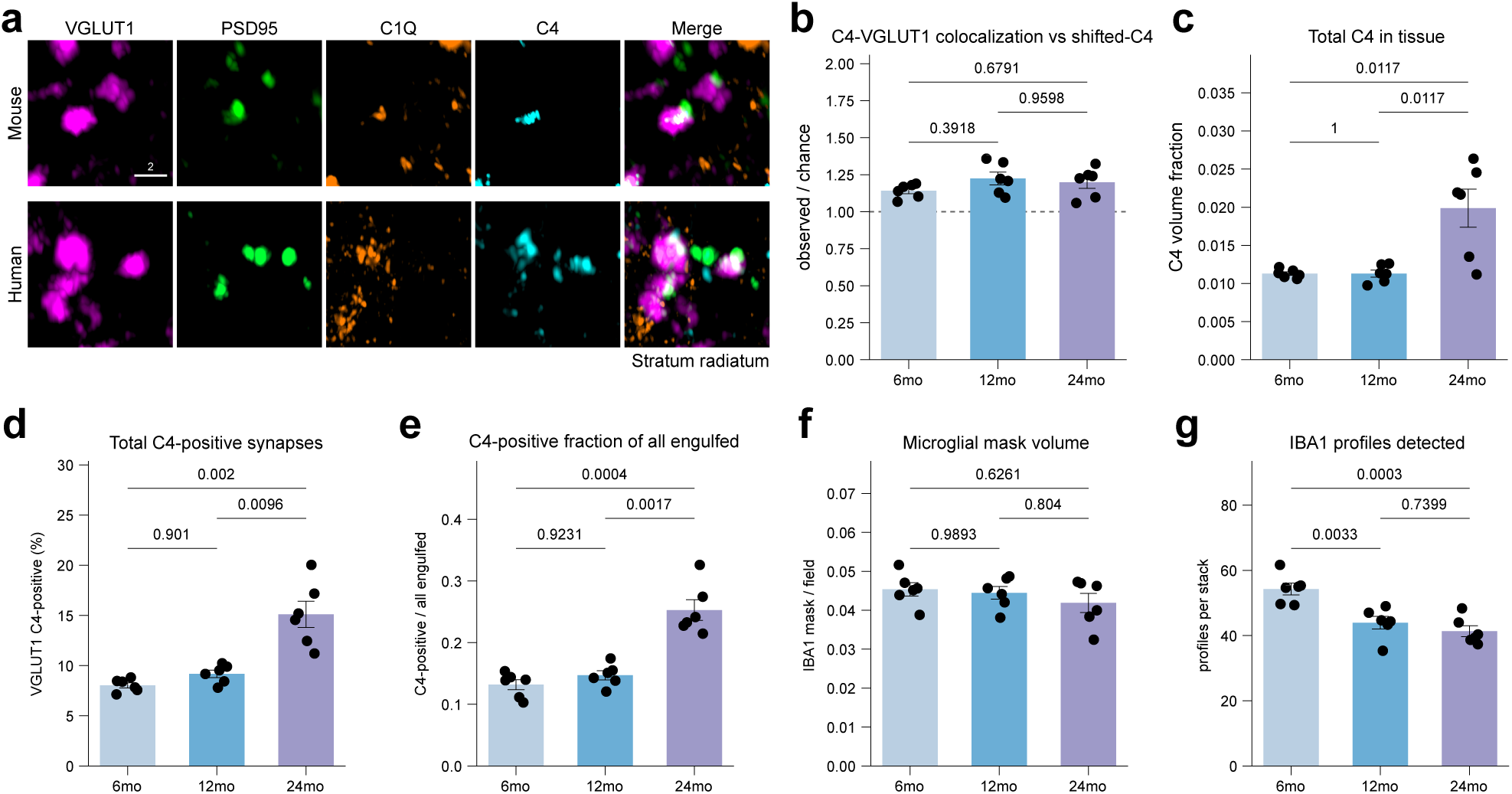
C4 colocalization with synaptic markers and controls for the microglial engulfment index. **a**, VGLUT1, PSD95, C1QA and C4 in stratum radiatum of mouse (top) and human (bottom) hippocampus. Scale bar, 2 µm. **b,** C4-VGLUT1 colocalization relative to a shifted-C4 null, expressed as observed over chance. Dashed line, chance; colocalization exceeded chance in every mouse (one-sample two-tailed t-test versus 1). **c**, C4 volume fraction of the imaged field. **d,** Percentage of VGLUT1 puncta that are C4-positive. **e,** C4-positive fraction of all engulfed VGLUT1 material within microglia. **f**, IBA1 mask volume per field. **g**, Number of IBA1 profiles per stack. In **b** to **g**, n = 6 mice per age; bars show mean ± SEM with individual mice overlaid; one-way ANOVA with Tukey’s post hoc test.

**Extended Data Figure 5.**
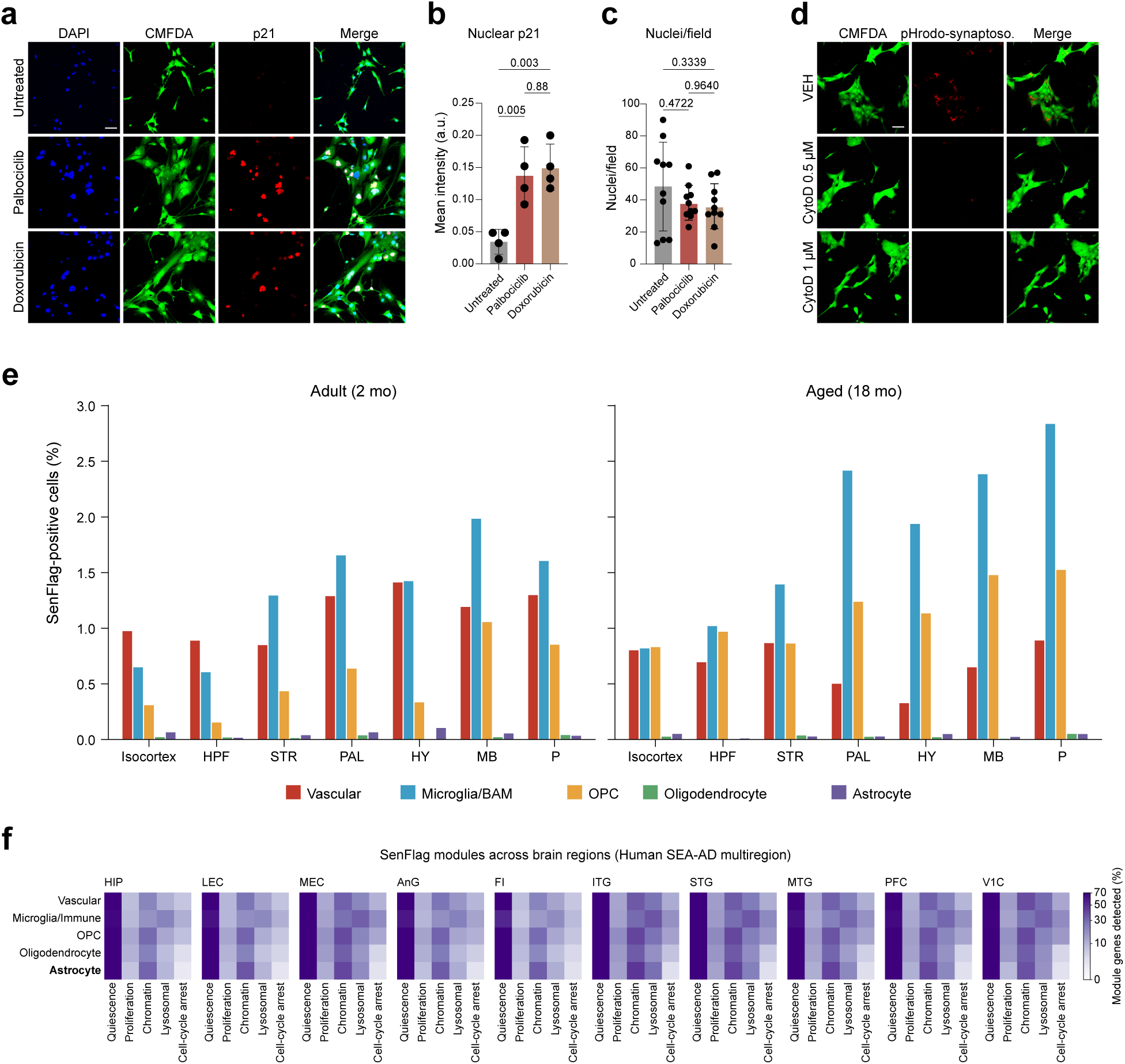
Senescence induction in cultured astrocytes and SenFlag across brain regions. **a**, DAPI, CMFDA and p21 in untreated, palbociclib-treated and doxorubicin-treated C8-D1A astrocytes, treated as in Fig. 3a. Scale bar, 50 µm. **b**, Nuclear p21 mean intensity. n = 4 per group. **c**, Nuclei per field. n = 10 regions of interest per group. **d,** CMFDA-labeled astrocytes and pHrodo-synaptosomes after treatment with vehicle or cytochalasin D at 0.5 or 1 µM. pHrodo signal was not detected within cytochalasin D-treated astrocytes. Scale bar, 50 µm. **e,** Percentage of SenFlag-positive cells by non-neuronal class across brain divisions in adult (2 months, left) and aged (18 months, right) mice, from the dataset in Fig. 3g. **f**, Percentage of genes detected per SenFlag module in each non-neuronal class across ten brain regions of the human SEA-AD multiregion dataset.^22^ In **b** and **c**, bars show mean ± SD with individual values overlaid; one-way ANOVA with Tukey’s post hoc test.

**Extended Data Figure 6.**
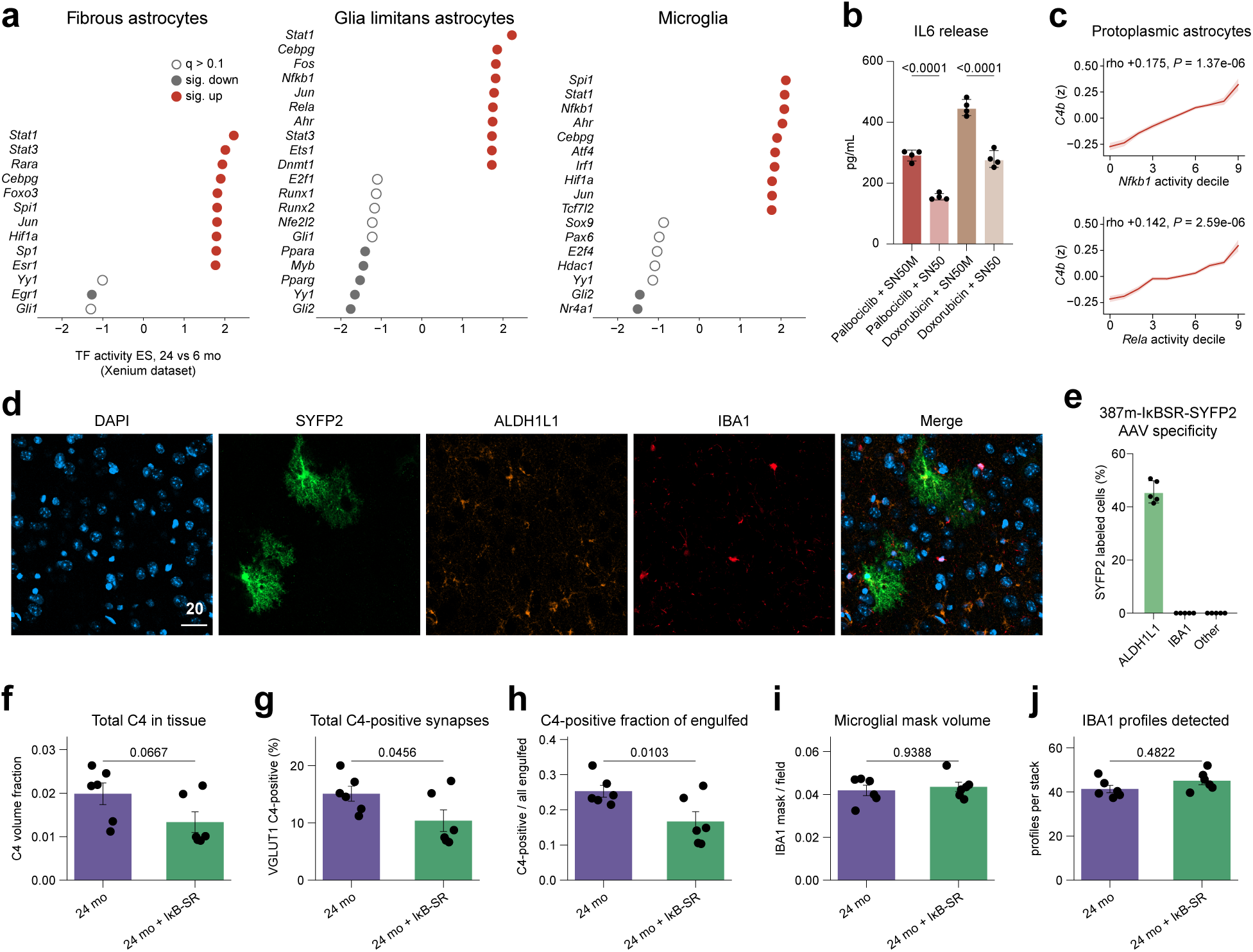
Transcription factor activity across cell types and validation of astrocyte-targeted NF-κB inhibition. **a**, Signed gene set enrichment analysis of CollecTRI transcription factor regulons, 24 versus 6 months, in fibrous astrocytes (left), glia limitans astrocytes (middle) and microglia (right), colored as in Fig. 4a. **b**, IL6 in culture supernatant measured by ELISA, in senescent astrocytes treated with SN50 or SN50M as in Fig. 4b. n = 4 per group; bars show mean ± SD with individual replicates overlaid; one-way ANOVA with Tukey’s post hoc test, with SN50 compared to SN50M within each drug. **c**, *C4b* expression across *Nfkb1* (top) and *Rela* (bottom) activity deciles in protoplasmic astrocytes, depth-adjusted. Lines, mean of decile means. ρ, Spearman correlation. **d**, DAPI, SYFP2, ALDH1L1 and IBA1 in CA1 stratum radiatum of mice given the 387m-IκBSR-SYFP2 vector. Scale bar, 20 µm. **e**, Percentage of ALDH1L1⁺ astrocytes, IBA1⁺ microglia and all remaining DAPI⁺ cells labeled by the 387m-IκBSR-SYFP2 vector. n = 5 mice. **f**, C4 volume fraction of the imaged field. **g,** Percentage of VGLUT1 puncta that are C4-positive. **h,** C4-positive fraction of all engulfed VGLUT1 material within microglia. **i**, IBA1 mask volume per field. **j**, Number of IBA1 profiles per stack. In **f** to **j**, n = 6 mice per group, tested jointly with the age groups in Extended Data Fig. 4c-g, which share the 24-month group; one-way ANOVA with Tukey’s post hoc test. Bars show mean ± SEM with individual mice overlaid.

**Supplementary Figure 1.**
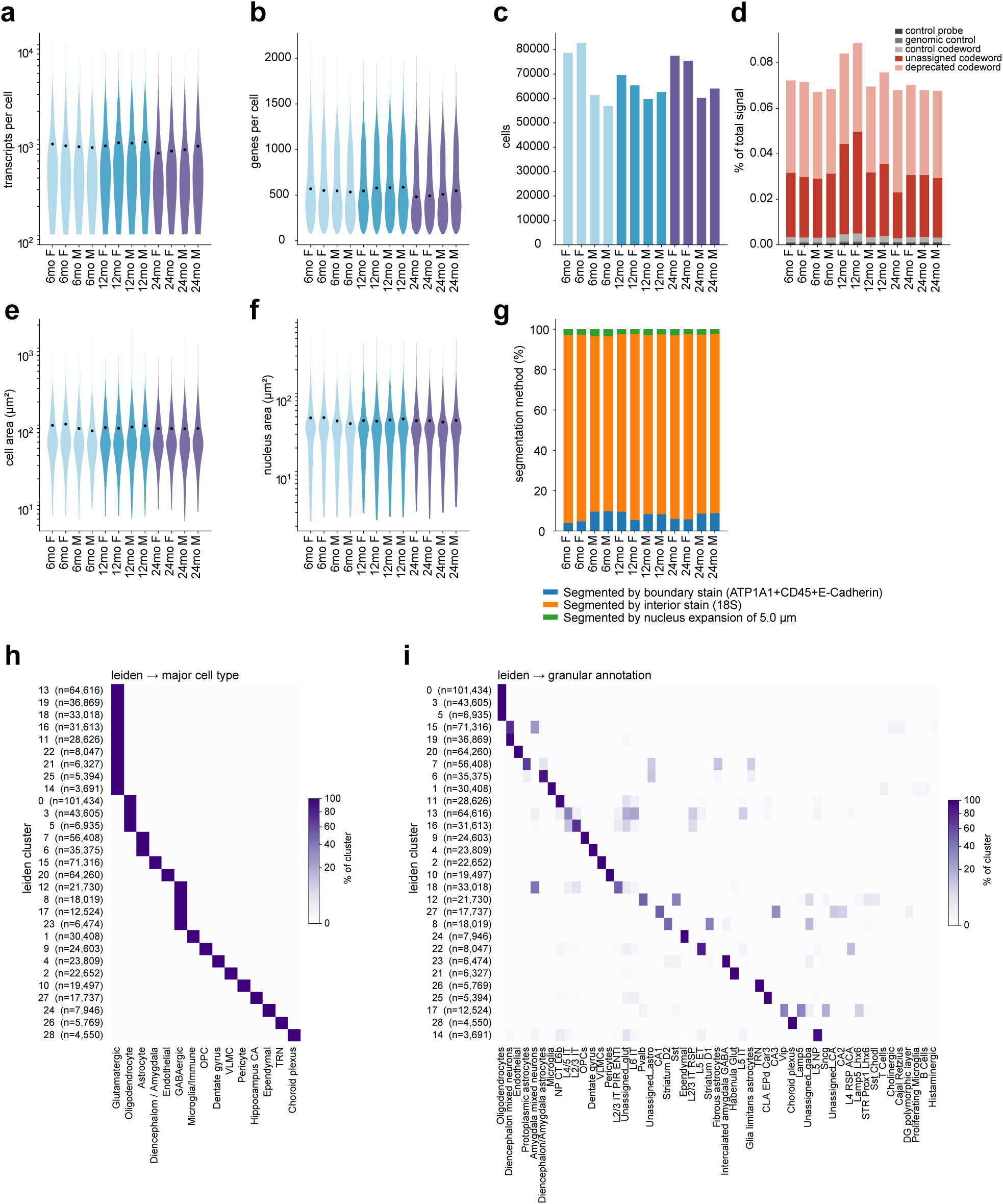
Quality control and clustering of the spatial transcriptomics dataset. **a**, Transcripts per cell in each of the 12 sections, two mice per sex per age. **b**, Genes per cell. **c**, Cells per section. **d**, Negative control signal as a percentage of total signal per section, split into control probes, genomic controls, control codewords, unassigned codewords and deprecated codewords. **e**, Cell area. **f**, Nucleus area. **g**, Percentage of cells assigned by each segmentation method: boundary stain (ATP1A1, CD45 and E-cadherin), interior stain (18S) or nucleus expansion of 5.0 µm. **h**, Correspondence between Leiden clusters and major cell types, as the percentage of each cluster assigned to each type. **i**, As in **h**, for the granular annotation. In **a**, **b**, **e** and **f**, violins show the per-cell distribution and points the median. Cluster sizes are given in parentheses in **h** and **i**.

## REFERENCES

1 Morrison, J. H. & Baxter, M. G. The ageing cortical synapse: hallmarks and implications for cognitive decline. Nat Rev Neurosci 13, 240–250 (2012). 10.1038/nrn3200

2 Chung, W. S. et al. Astrocytes mediate synapse elimination through MEGF10 and MERTK pathways. Nature 504, 394–400 (2013). 10.1038/nature12776

3 Lee, J. H. et al. Astrocytes phagocytose adult hippocampal synapses for circuit homeostasis. Nature 590, 612–617 (2021). 10.1038/s41586-020-03060-3

4 Byun, Y. G. et al. Stress induces behavioral abnormalities by increasing expression of phagocytic receptor MERTK in astrocytes to promote synapse phagocytosis. Immunity 56, 2105–2120.e2113 (2023). 10.1016/j.immuni.2023.07.005

5 Stevens, B. et al. The classical complement cascade mediates CNS synapse elimination. Cell 131, 1164–1178 (2007). 10.1016/j.cell.2007.10.036

6 Schafer, D. P. et al. Microglia sculpt postnatal neural circuits in an activity and complement-dependent manner. Neuron 74, 691–705 (2012). 10.1016/j.neuron.2012.03.026

7 Dejanovic, B. et al. Complement C1q-dependent excitatory and inhibitory synapse elimination by astrocytes and microglia in Alzheimer’s disease mouse models. Nat Aging 2, 837–850 (2022). 10.1038/s43587-022-00281-1

8 Hong, S. et al. Complement and microglia mediate early synapse loss in Alzheimer mouse models. Science 352, 712–716 (2016). 10.1126/science.aad8373

9 Shi, Ǫ., et al. Complement C3-Deficient Mice Fail to Display Age-Related Hippocampal Decline. J Neurosci 35, 13029–13042 (2015). 10.1523/jneurosci.1698-15.2015

10 Liddelow, S. A. et al. Neurotoxic reactive astrocytes are induced by activated microglia. Nature 541, 481–487 (2017). 10.1038/nature21029

11 Clarke, L. E. et al. Normal aging induces A1-like astrocyte reactivity. Proc Natl Acad Sci U S A 115, E1896–e1905 (2018). 10.1073/pnas.1800165115

12 Habib, N. et al. Disease-associated astrocytes in Alzheimer’s disease and aging. Nat Neurosci 23, 701–706 (2020). 10.1038/s41593-020-0624-8

13 Lee, E. et al. A distinct astrocyte subtype in the aging mouse brain characterized by impaired protein homeostasis. Nat Aging 2, 726–741 (2022). 10.1038/s43587-022-00257-1

14 Kahng, J. A. et al. High-confidence and high-throughput quantification of synapse engulfment by oligodendrocyte precursor cells. Nat Protoc 20, 407–439 (2025). 10.1038/s41596-024-01048-1

15 Lee, S. Y. et al. Aberrant excitatory neuronal ERBB4 promotes Alzheimer’s disease pathology. Nature (2026). 10.1038/s41586-026-10964-z

16 Mich, J. K. et al. Enhancer-AAVs allow genetic access to oligodendrocytes and diverse populations of astrocytes across species. bioRxiv (2025). 10.1101/2023.09.20.558718

17 Jin, K. et al. Brain-wide cell-type-specific transcriptomic signatures of healthy ageing in mice. Nature 638, 182–196 (2025). 10.1038/s41586-024-08350-8

18 Sekar, A. et al. Schizophrenia risk from complex variation of complement component 4. Nature 530, 177–183 (2016). 10.1038/nature16549

19 Altulea, A., Mackedenski, S., Nehme, J. & Demaria, M. SenFlag gene signature identifies senescent cells in mouse and human tissues through a conserved core transcriptional program. Embo j 45, 5580–5606 (2026). 10.1038/s44318-026-00845-6

20 Saul, D. et al. A new gene set identifies senescent cells and predicts senescence-associated pathways across tissues. Nat Commun 13, 4827 (2022). 10.1038/s41467-022-32552-1

21 Schubert, M. et al. Perturbation-response genes reveal signaling footprints in cancer gene expression. Nat Commun 9, 20 (2018). 10.1038/s41467-017-02391-6

22 Travaglini, K. J. et al. Multiregional single-cell profiling reveals shared and specialized cellular vulnerability in Alzheimer’s disease. bioRxiv (2026). 10.64898/2026.07.01.734821

23 Zhu, Y. et al. The Achilles’ heel of senescent cells: from transcriptome to senolytic drugs. Aging Cell 14, 644–658 (2015). 10.1111/acel.12344

24 Muller-Dott, S. et al. Expanding the coverage of regulons from high-confidence prior knowledge for accurate estimation of transcription factor activities. Nucleic Acids Res 51, 10934–10949 (2023). 10.1093/nar/gkad841

25 Badia, I. M. P. et al. decoupleR: ensemble of computational methods to infer biological activities from omics data. Bioinform Adv 2, vbac016 (2022). 10.1093/bioadv/vbac016

26 Chien, Y. et al. Control of the senescence-associated secretory phenotype by NF-kappaB promotes senescence and enhances chemosensitivity. Genes Dev 25, 2125–2136 (2011). 10.1101/gad.17276711

27 Rapino, F. et al. Small-molecule screen reveals pathways that regulate C4 secretion in stem cell-derived astrocytes. Stem Cell Reports 18, 237–253 (2023). 10.1016/j.stemcr.2022.11.018

28 Wang, C. et al. Microglia mediate forgetting via complement-dependent synaptic elimination. Science 367, 688–694 (2020). 10.1126/science.aaz2288

29 Yilmaz, M. et al. Overexpression of schizophrenia susceptibility factor human complement C4A promotes excessive synaptic loss and behavioral changes in mice. Nat Neurosci 24, 214–224 (2021). 10.1038/s41593-020-00763-8

30 Chen, Z. P. et al. GABA-dependent microglial elimination of inhibitory synapses underlies neuronal hyperexcitability in epilepsy. Nat Neurosci 28, 1404–1417 (2025). 10.1038/s41593-025-01979-2

31 Zhou, T. et al. Microglial debris is cleared by astrocytes via C4b-facilitated phagocytosis and degraded via RUBICON-dependent noncanonical autophagy in mice. Nat Commun 13, 6233 (2022). 10.1038/s41467-022-33932-3

32 Graves, S. I., Del Cioppo Vasques, P. V. & Baker, D. J. Senescent cell heterogeneity in brain aging and neurodegenerative disease. Neuron 114, 3324–3339 (2026). 10.1016/j.neuron.2026.06.020

33 Escartin, C. et al. Reactive astrocyte nomenclature, definitions, and future directions. Nat Neurosci 24, 312–325 (2021). 10.1038/s41593-020-00783-4

34 Gorgoulis, V. et al. Cellular Senescence: Defining a Path Forward. Cell 179, 813–827 (2019). 10.1016/j.cell.2019.10.005

35 Suryadevara, V. et al. SenNet recommendations for detecting senescent cells in different tissues. Nat Rev Mol Cell Biol 25, 1001–1023 (2024). 10.1038/s41580-024-00738-8

36 Schafer, M. J. et al. Senotypes define the diverse landscape of senescent cells. Nat Aging 6, 1771–1780 (2026). 10.1038/s43587-026-01148-5

37 Sloan, N. X. et al. Uncovering the signatures of aging and senescence in the human dorsolateral prefrontal cortex. Cell Genom 6, 101127 (2026). 10.1016/j.xgen.2025.101127

38 Bussian, T. J. et al. Clearance of senescent glial cells prevents tau-dependent pathology and cognitive decline. Nature 562, 578–582 (2018). 10.1038/s41586-018-0543-y

39 He, A. et al. Amygdala astrocyte senescence drives stress-induced anxiety and hyperglycemia. Cell Metab 38, 1385–1403.e1310 (2026). 10.1016/j.cmet.2026.03.006

40 Schmidt, S. F. et al. Acute TNF-induced repression of cell identity genes is mediated by NFκB-directed redistribution of cofactors from super-enhancers. Genome Res 25, 1281–1294 (2015). 10.1101/gr.188300.114

41 Stellwagen, D. & Malenka, R. C. Synaptic scaling mediated by glial TNF-alpha. Nature 440, 1054–1059 (2006). 10.1038/nature04671

42 Hyman, B. T. et al. National Institute on Aging-Alzheimer’s Association guidelines for the neuropathologic assessment of Alzheimer’s disease. Alzheimers Dement 8, 1–13 (2012). 10.1016/j.jalz.2011.10.007

43 Ben-Simon, Y. et al. A suite of enhancer AAVs and transgenic mouse lines for genetic access to cortical cell types. bioRxiv (2024). 10.1101/2024.06.10.597244

44 Meylan, E. et al. Requirement for NF-kappaB signalling in a mouse model of lung adenocarcinoma. Nature 462, 104–107 (2009). 10.1038/nature08462

45 Brambilla, R. et al. Inhibition of astroglial nuclear factor kappaB reduces inflammation and improves functional recovery after spinal cord injury. J Exp Med 202, 145–156 (2005). 10.1084/jem.20041918

46 Chan, K. Y. et al. Engineered AAVs for efficient noninvasive gene delivery to the central and peripheral nervous systems. Nat Neurosci 20, 1172–1179 (2017). 10.1038/nn.4593

